# VERIPHYT unifies plant literature, ontologies and causal reasoning for gene discovery and perturbation design

**DOI:** 10.64898/2026.12.19.775414

**Authors:** Manoj Itharajula, Mads Harder Møller, Shan Chun Lim, Deyang Xu, Eugene Koh, Marek Mutwil

## Abstract

Experimental findings in plant biology are scattered across hundreds of thousands of articles, leaving most sequenced plant genes without curated functional annotations and making multi-step biological questions difficult to answer reliably. Here we present VERIPHYT (*Verified Evidence for Regulation, Interactions, Pathways, Homologs & Yield Traits*), an evidence-grounded discovery and causal-reasoning platform built on 14.5 million passage-linked statements from 107,960 plant publications. Resolving gene mentions in literature generated 1.17 million literature-supported Gene Ontology assignments across 51,754 genes in 1,183 species, expanding functional annotation across model plants and crops. Unlike conventional chatbots that return partial examples, VERIPHYT retrieves complete, verifiable inventories for multi-criterion queries, exposes understudied family members and prioritizes uncharacterized crop homologs. By integrating directional evidence from mutant and overexpression studies, VERIPHYT predicts phenotypic and metabolic shifts from gene expression changes, designs pleiotropy-screened genetic modifications and resolves conflicting findings across experimental conditions, turning scattered literature into a computable framework for crop design (https://veriphyt.connectome.tools/).

## Introduction

Experimental plant biology produces functional insights far faster than manual curation can capture them. Across *Arabidopsis thaliana*, major crops and non-model species, hundreds of thousands of papers describe mutant phenotypes, protein interactions, transcriptional cascades and stress responses, yet the vast majority of plant genes remain unannotated or sparsely described in reference databases (Sreedasyam et al., 2023; Reiser et al., 2024)↗↗. General-purpose large language models and human-centric biomedical agents (Jin et al., 2024)↗ (Lobentanzer et al., 2025)↗ offer natural-language access to scientific concepts, but in plant research they frequently fabricate citations (Walters and Wilder, 2023)↗, conflate identically named paralogs across species (Yu et al., 2026)↗, return only a handful of famous examples when asked for a complete gene list and collapse opposing, condition-dependent findings into a single unverified claim.

Recent plant knowledge graphs and domain-adapted AI platforms have improved literature traceability. KnetMiner connected multi-omics datasets with text-mined associations to prioritize genes beneath trait loci (Hassani-Pak et al., 2021)↗, and PlantConnectome extracted nearly five million relationships from more than 71,000 plant abstracts linked to PubMed identifiers (Lim et al., 2025)↗. Conversational systems including PlantGPT (Zhang et al., 2025)↗, SeedLLM·Rice (Yang et al., 2025)↗ and PlantScience.ai (Yu et al., 2026)↗ have further paired retrieval-augmented generation (Lewis et al., 2020)↗ or automated knowledge graphs with natural-language interfaces. Biological questions may concern a single entity, such as “What is BAK1?”, or multiple entities, such as “Does BAK1 interact with BRI1?”. In a knowledge graph, a direct relationship between two entities constitutes a single hop, whereas a path connecting them through one or more intermediate entities involves multiple hops. For example, identifying proteins that interact with both BAK1 and BRI1 requires tracing two interactions through a shared partner.

However, four major needs of working plant biologists remain unmet. First, vast amounts of experimental functional evidence sit inside full-text articles without being systematically converted into canonical, gene-level functional annotations across model plants and crops. Second, when researchers ask complex multi-criterion questions, such as identifying all auxin-regulated transcription factors that control phenylpropanoid biosynthesis or all plasma-membrane proteins carrying a specific receptor-kinase architecture, prose-based chatbots summarize a few prominent candidates rather than retrieving the complete, uncapped inventory with verifiable links for every criterion. Third, biologists routinely need to move from literature to experimental perturbation: standard enrichment tools list broad functional categories in an RNA-seq experiment without predicting whether downstream pathways or metabolites will rise or fall. Currently, no existing literature agent runs causal mutant and overexpression evidence in reverse to design genetic perturbations that improve a target trait without incurring growth or yield penalties. Fourth, apparent contradictions across plant papers often reflect real biological switches across light regimes, organs, developmental stages or hormone concentrations (Zhong et al., 2012; Li et al., 2017)↗↗ rather than noise, requiring tools that stratify opposing studies by condition and assay strength instead of averaging them away.

Here we introduce VERIPHYT (Verified Evidence for Regulation, Interactions, Pathways, Homologs & Yield Traits) to bridge literature evidence and functional genomics. From an expanded graph of 14.5 million passage-linked statements extracted across 107,960 publications, we resolved gene mentions in context to perform a comprehensive Gene Ontology (GO) annotation spanning 1.17 million gene-GO assignments across 51,754 genes in several plant species, multiplying available functional annotations and illuminating thousands of genes lacking curated experimental GO records (Ashburner et al., 2000; The Gene Ontology Consortium, 2026)↗↗.

By unifying this signed causal graph with Pfam (Paysan-Lafosse et al., 2025)↗, InterPro (Blum et al., 2025)↗, PANTHER (Thomas et al., 2022)↗, MapMan4 (Schwacke et al., 2019)↗ and local sequence alignment (Buchfink et al., 2021)↗ (Eddy, 2011)↗, VERIPHYT supports complete inventory retrieval and causal experimental reasoning within an interactive tabular and network workspace. Biologists can query bare gene identifiers, metabolites or uncharacterized DNA and protein sequences; retrieve complete multi-step regulatory or multi-ontology gene inventories; expose understudied (“dark proteome”) family members alongside translational crop CRISPR candidates; predict directional phenotypic and metabolic consequences directly from DESeq2 (Love et al., 2014)↗ differential-expression tables; design pleiotropy-screened single-gene knockouts and overexpressors for desired trait combinations; and resolve condition-dependent disagreements across published studies.

## Results

### LLM-guided prompt optimization

In LLM-based knowledge graph (KG) construction, prompt design can affect edge precision and recall. The amount of source text included in each prompt can also affect extraction performance. To optimize our extraction prompt, we selected four primary research articles from four different journals to capture diversity in plant systems, biological processes and experimental approaches. The selected studies covered citrus (Chen et al., 2024)↗, *Arabidopsis* (Bringmann et al., 2012)↗, papaya (Fu et al., 2017)↗ and tomato (Schrager-Lavelle et al., 2019)↗, encompassing diverse biological relationships, including transcriptional regulation, protein–protein interactions and genotype–phenotype associations. We manually curated the relationships reported in these studies to construct a gold-standard KG for evaluating prompt performance (Figure S1A). Of the 1,557 scored statements, 590 came from Results and 518 from Discussion. Together these sections accounted for 71% of the reference set (Figure S1B).

Using the highest performing LLMs to process a large corpus of text can be cost prohibitive, and therefore we set to identify a LLM that balanced good performance and low per token cost. Claude Haiku 4.5, with extended thinking off, recovered the reference relationships most accurately when it read one section of one paper at a time (mean F1, 0.679). The F1 score fell to 0.540 when matching sections from different papers were pooled and to 0.505 when it read each paper as a whole. GPT-5.1 reached a higher mean F1 of 0.837 on individual sections (Figure S1C). At the historical rates, the estimated cost for a separate ten-paper batch was US$9.30 with GPT-5.1 and US$1.70 with Haiku (Figure S1D). Across input formats on the four-paper benchmark, GPT-5.1 averaged 24.4 minutes and Haiku averaged 1.1 minutes (Figure S1E). We therefore chose Haiku for corpus-wide extraction.

The starting prompt (Table S1) and Haiku yielded a baseline F1 score of 0.635, reflecting low recall (∼0.48) alongside high precision (∼0.93) on the conservative initial instructions. This indicated that while Haiku produced few false-positive edges, it missed many relationships present in the curated reference graph. Because precision, recall and schema-rule violations could be scored automatically, we deployed an iterative Claude Code prompt-optimization loop on Haiku’s instructions, raising development F1 from 0.635 to 0.850 in the first revision and 0.855 at iteration 9 (mean 0.844, SD 0.035 across five repeats; Figure 1A). Most of this gain came from broadening relationship coverage to include classification, temporal, descriptive and functional statements, explicitly capturing mutant phenotypes, keeping experimental conditions out of entity names and revising the worked examples to replace specific entities present in gold-standard benchmark with entities from other areas of plant biology. The optimized extraction prompt is also provided in Table S1.

**Figure 1.**
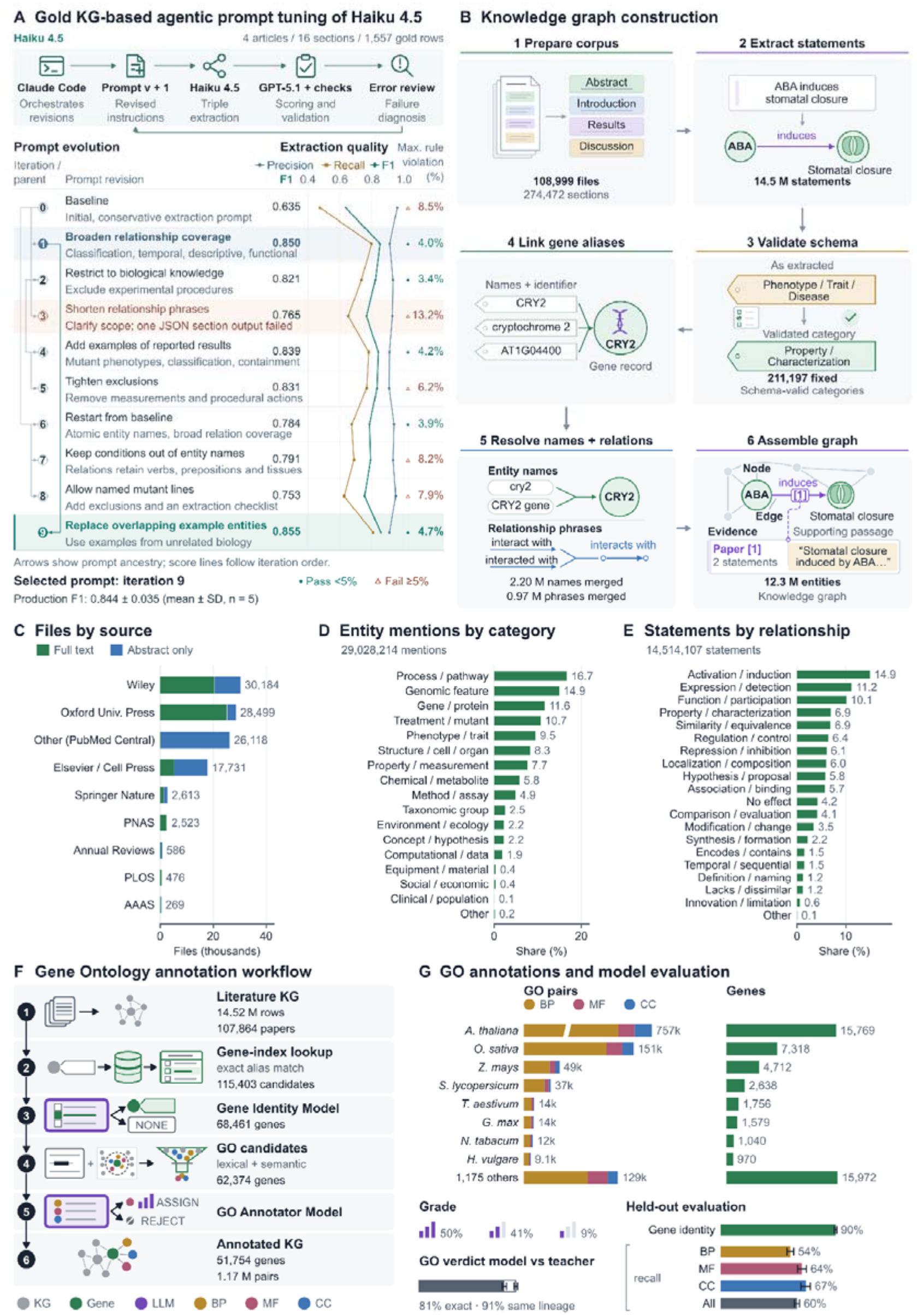
Knowledge graph construction and Gene Ontology annotation of plant genes. (A) Iterative prompt optimization of Claude Haiku 4.5 against 1,557 curated statements from 16 sections of four plant papers. Curves track precision (blue), recall (gold), and F1 (green) across iterations 0 to 9 alongside maximum schema-rule violation rates (teal circles, < 5% pass; orange triangles, >= 5% fail), reaching 0.855 development F1 at iteration 9 (0.844 +/- 0.035 across five repeat runs). (B) Six-step knowledge graph assembly: segmenting 108,999 source files (107,960 papers) into 274,472 sections (1), extracting 14.5 million directed triples with Haiku 4.5 (2), repairing 211,197 schema categories (3), linking gene aliases to canonical loci (4), merging synonymous entity names and relationship phrases (5), and linking 12.3 million entities to supporting passages (6). (C) Source files by publisher or repository, separating full-text contributions (green; 55,410 files) from abstract-only files (blue; 53,589 files). (D) Percentage distribution of 29.0 million entity mentions across 16 biological categories plus “Other”. (E) Percentage distribution of 14.5 million statements across 19 relationship categories plus “Other” (“No effect” denotes explicit null results). (F) Six-step Gene Ontology (GO) annotation pipeline: matching KG gene mentions to alias indexes (1, 2), disambiguating loci in passage context with a fine-tuned model (3), retrieving lexical and semantic GO candidates (4), and scoring per-gene evidence with a verdict model (5) to yield 1.17 million gene-to-GO pairs across 51,754 genes in 1,183 species (6). (G) Annotated gene-to-GO pairs by species and GO branch (BP, gold; MF, rose; CC, blue; Arabidopsis shown with an axis break) alongside distinct gene counts (green). Bottom plots show the share of each evidence grade: STRONG (experimental evidence code), MODERATE (author statement codes) and WEAK (no evidence code; based on family similarity or ambiguous statements),, student-versus-teacher agreement (81% exact, 91% same lineage), and held-out test accuracy for gene identity (89.8%) and curated UniProt-GOA recall (59.6% overall; whiskers, 95% CI).

### Construction of a new knowledge graph with 14.5 million edges and 12.3 million nodes

In order to build our plant literature knowledge graph, we shortlisted a series of plant-specific and broad-scope journals which also publish plant-based research. We collected all available open-access full texts from 16 plant-specific journals. For 15 broad-scope journals, we searched PubMed using the names and aliases of approximately 28,000 *Arabidopsis thaliana* genes to identify plant articles (Figure S2A). These two publisher collections yielded 59,650 and 3,078 records, respectively (Figure S2B,C). We collected 108,999 article records (full texts or abstracts) from publishers, PubMed and PubMed Central. Because some papers appeared in more than one source, these records represented 107,960 distinct papers. The 108,999 records provided 274,472 sections for extraction (Figure 1B). Among the 107,960 papers, 54,483 contributed evidence from beyond the abstract and 53,477 contributed abstract evidence only (Figure S2D). Across collection routes, 77,153 papers appeared in the target plant-specific journals, 4,060 in the target broad-scope journals and 26,747 in other venues (Figure S2E–G). Wiley and Oxford University Press supplied the most source files, 30,184 and 28,499, respectively (Figure 1C).

Each extracted statement connects two entities and retains the passage from which it was drawn. We corrected 211,197 relationship-category assignments (Figure 1B, step 3) and used rule-based normalization before merging equivalent names and phrases. For instance, the merge checks kept qualified relationships such as “may regulate” separate from “regulates” (Figure S3A). This helps to preserve the degree of certainty expressed in the original passage. Also, in order to consolidate evidence reported under different names for the same gene, we performed gene-alias mapping as a separate step. For example, both CRY2 and cryptochrome 2 were mapped to the Arabidopsis locus AT1G04400 (Figure 1B, step 4). The resolution reduced 14,490,710 distinct entity names to 12,298,164, and 3,231,289 distinct relationship phrases to 2,262,147 (Figure S3D,E). Two independent passes of Claude Opus 4.6 agreed on 861 of 915 sampled entity-name pairs. Against those agreed labels, the merge model achieved 0.86 precision, 0.82 recall and 0.84 F1 (Figure S3C).

The 14,514,107 extracted statements contain 29,028,214 entity mentions, counting each subject and object once per statement (Figure 1D,E). Processes and pathways accounted for 16.7% of mentions, genomic features for 14.9% and genes or proteins for 11.6%. Among statements, 14.9% described activation or induction, 6.1% repression or inhibition and 4.2% an explicitly observed absence of an effect. These proportions describe what the collected papers reported and the extractor retained.

### Linking knowledge graph entities to genes enables large-scale Gene Ontology annotation from the literature

To make the KG searchable by gene and by biological function, we linked its entities to specific genes and assigned Gene Ontology (GO) terms to these genes based on the evidence in the KG. Most of this evidence has not been curated before, as only 9,573 (9.0%) of the 106,113 papers in our corpus with a PubMed identifier are cited as a source for GO annotations of plant genes in UniProt-GOA (Huntley et al., 2015)↗. The annotation was done in two steps, in which one fine-tuned model (The Gene Identity Model) determines which gene an entity refers to, and a second (The GO Annotator Model) assigns GO terms to that gene based on its KG statements (Figure 1F). Using a plant gene index derived from 10 general and species-specific databases containing 59,266,673 aliases for 18,588,792 gene records across 9,105 plant taxa, our Gene Identity Model identified 68,453 genes from 1,469 plant taxa, which are connected to 3,335,184 KG statements (Figure S4A). For these genes, our GO Annotator Model generated 1,172,373 distinct gene–GO pairs across 51,754 genes and 1,183 species, each linked to the KG statements that support it (Figure S4B). Coverage was concentrated in Arabidopsis (756,955 pairs for 15,769 genes), followed by rice (150,692 pairs for 7,318 genes) and maize (49,108 pairs for 4,712 genes; Figure 1G). The GO Annotator Model also grades the evidence for each pair; STRONG when an experiment directly shows the annotated function (50% of pairs), MODERATE when the function is stated by the authors or only implied by an experiment (41%), and WEAK when the support is limited to, for example, sequence similarity or a definition of the gene (9%; Figure 1G).

On held-out papers, the Gene Identity Model agreed with the reference labels for 89.8% of 5,653 gene mentions, but was less reliable outside Arabidopsis (90.2% for Arabidopsis, 84.0% for rice, 79.6% for maize and 73.7% for other plants; Figure S4C). The annotations recovered 59.6% of 3,151 curated UniProt-GOA terms, either exactly or through a more specific term, and reached a more general term for a further 19.8% (Figure S4D). The GO Annotator Model chose exactly the same terms as its teacher model in 80.7% of 1,453 held-out validation questions, and terms on the same lineage in 91.3% (Figure S4E).

The annotations only partly overlap with existing records. Of 47,268 annotations from held-out papers, 12.1% were identical to a UniProt-GOA term of the same gene, whereas 22.8% were unrelated to all of them (Figure S4F). Most gene–GO pairs extend the experimental record, since 42.5% were on a new GO branch and 43.0% involved genes with no experimental annotation in that GO aspect (Figure S4G). Based on a sample of 3,090 pairs, two language models found support in the cited KG statements for an estimated 87.5% (Claude Opus 5) and 79.9% (Claude Sonnet 5) of the pairs, and judged 65.8% and 65.4% to be acceptable, as either the term a curator would choose or a correct but too general term (Figure S4H). The annotations are therefore best used to identify genes and terms for follow-up, where the cited statements can be inspected.

### Tracing a two-part biological question back to the literature

Two questions about the same pair of proteins can require different searches. A single-hop search checks for a direct link between the proteins in the knowledge graph, such as a reported interaction. A multi-hop search follows two or more links, for example to identify a third protein that interacts with both. VERIPHYT (Verified Evidence for Regulation, Interactions, Pathways, Homologs & Yield Traits) chooses a search according to what the question asks (Figure 2A). A definition can be answered from a cited description, whereas a question about relationships requires a search of the graph. Other routes retrieve ontology members or protein domains. For a follow-up question, the system can use the preceding exchange to identify the genes or processes under discussion. On the graph route, it resolves names and aliases, searches for matching nodes and can use a similarity search when names differ. A direct question may need only one relationship. For a question with several conditions, the system looks for a shared node, reviews the supporting relationships and makes the corresponding passages and publication identifiers available alongside the answer.

**Figure 2.**
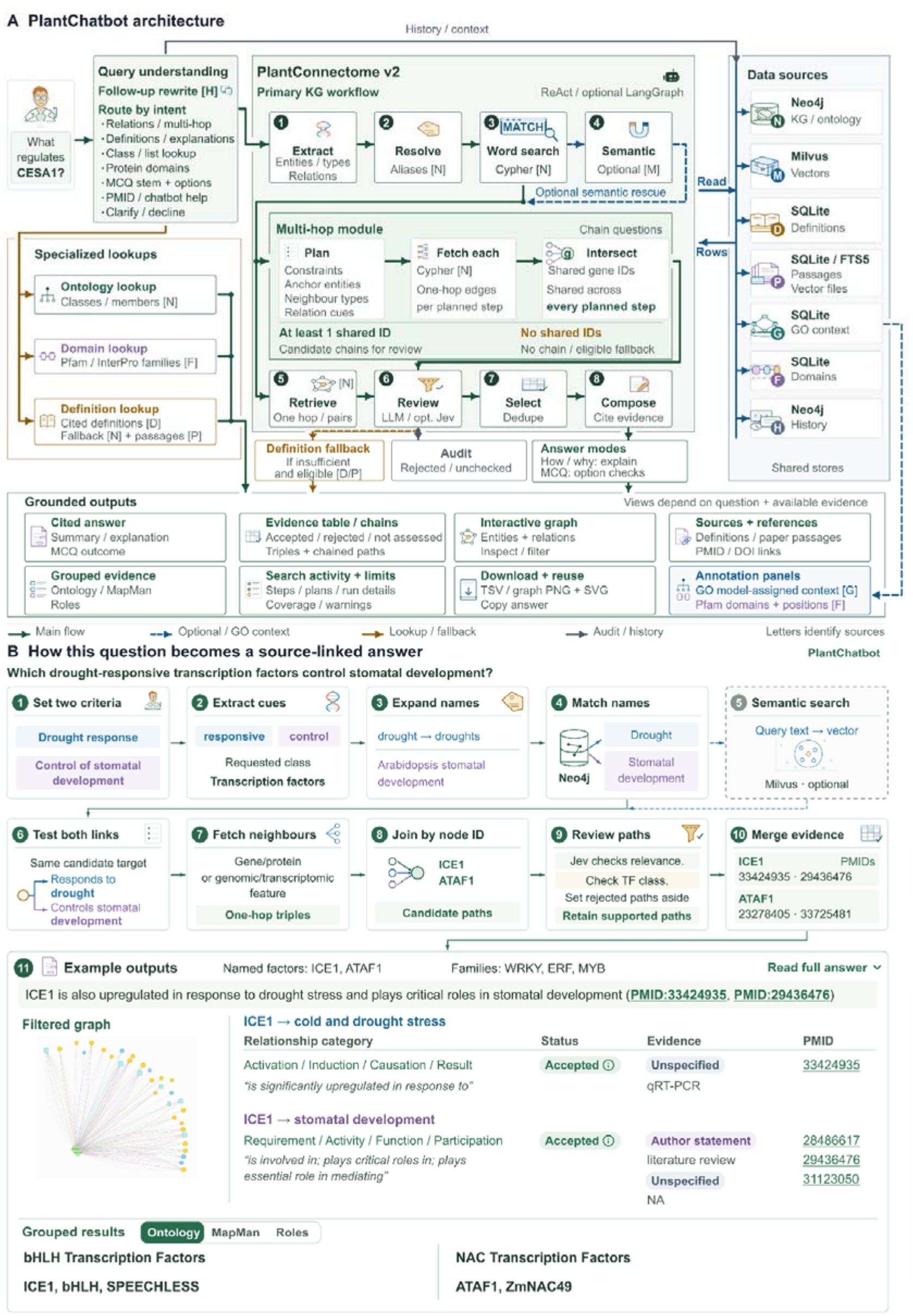
VERIPHYT architecture and retrieval of evidence for a plant biology question. (A) Query-routing architecture and data stores. Incoming questions are rewritten from session history [H] when needed and routed either to specialized lookups (brown arrows: ontology classes [N], protein domains [F], or cited definitions [D]) or to the eight-step PlantConnectome v2 graph workflow (green arrows: entity/relation extraction, alias resolution, Neo4j Cypher matching [N], optional Milvus vector search [M], multi-hop node-ID intersection, passage retrieval [P], LLM relevance verification, deduplication, and cited answer synthesis), populating synchronized answer, table, network, GO [G], and domain [F] views. (B) Worked trace for “Which drought-responsive transcription factors control stomatal development?” VERIPHYT decomposes the two criteria and target class (steps 1 to 5), fetches one-hop neighbors in Neo4j and intersects shared candidate node IDs (steps 6 to 8), verifies transcription-factor membership and path relevance (steps 9, 10), and returns cited outputs (step 11: hub-filtered network graph, passage-linked evidence rows for ICE1 across tea, maize, and Arabidopsis (Kanaoka et al., 2008)↗, and family-grouped bHLH and NAC results).

We asked, “Which drought-responsive transcription factors control stomatal development?” Evidence for drought responsiveness and regulation of stomatal development may come from different studies. VERIPHYT retrieved evidence for drought response and stomatal development separately, then joined records that shared a candidate node. The response identified ICE1 and ATAF1 as candidates and stated that “ICE1 is also upregulated in response to drought stress and plays critical roles in stomatal development” (Figure 2B). Samarina et al. measured increased *ICE1* expression in tea under drought and cold (Samarina et al., 2020)↗. The second retrieved paper studied how maize *ZmICE1a* and *OPAQUE11* regulate *ZmYoda* in endosperm (Feng et al., 2018)↗. The evidence for a role of *ICE1* in stomatal differentiation comes from *Arabidopsis* (Kanaoka et al., 2008)↗. Although grouped under ICE1, these studies involved different species and tissues. The retrieved evidence alone does not establish whether either transcription factor regulates stomatal development in response to drought. Readers can examine the evidence supporting each link in the accompanying table.

### VERIPHYT won 65.65% of paired definition judgments and 77.66% of task-completion verdicts

We evaluated the question-answering performance of VERIPHYT and the recently published knowledge graph-based tool <u>PlantScience.ai</u> (Yu et al., 2026)↗ using 683 single-entity definition questions across 17 biological categories (see Figure 3A(ii) for question selection). For each question, Claude Haiku 5.5 compared VERIPHYT’s answer with the PlantScience.ai answer in the authors’ published supplement. The judge assessed four criteria in both answer orders. Of 5,464 judgments, VERIPHYT won 3,587, PlantScience.ai won 1,238 and 639 were ties. VERIPHYT’s win rate, with ties included in the denominator, was 65.65% (95% confidence interval 63.18–68.14%, Figure 3A(i)). We estimated the interval by resampling questions, keeping all four criteria and both orders together for each question. Table S2 lists both responses and all eight verdicts for each of the 683 questions.

**Figure 3.**
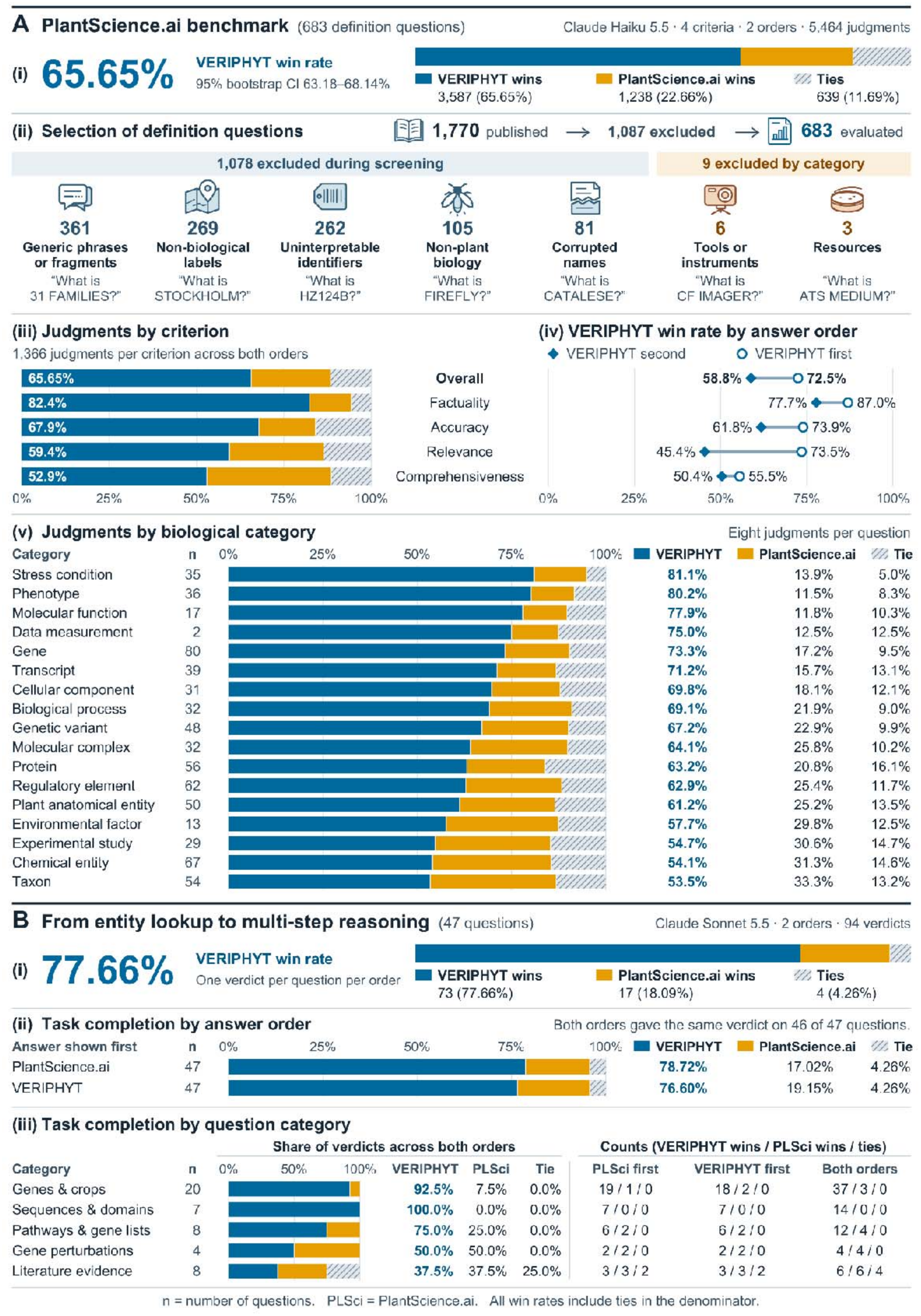
Pairwise evaluation of VERIPHYT and PlantScience.ai answers to 683 plant biology definition questions and 47 questions ranging from entity lookup to multi-step reasoning. (A) PlantScience.ai benchmark. (i) Overall blinded comparison by Claude Haiku 5.5 across four criteria and both presentation orders (5,464 judgments total). VERIPHYT won 3,587 judgments (65.65%, blue, 95% bootstrap CI 63.18% to 68.14%), PlantScience.ai won 1,238 (22.66%, orange), and 639 were ties (11.69%, gray hatching). (ii) Question selection funnel from 1,770 published PlantScience.ai prompts (Yu et al., 2026)↗, showing counts and examples for 1,078 malformed or non-plant items removed during initial screening (blue) and nine tool or resource items excluded post-judging in the original evaluation (peach), leaving 683 questions. (iii) Judgment shares across both answer orders for comprehensiveness (52.9% VERIPHYT win rate), relevance (59.4%), factuality (82.4%), and accuracy (67.9%). (iv) VERIPHYT strict win rates when presented first (open circles, 72.5% overall) versus second (filled diamonds, 58.8% overall) across each criterion. (v) Judgment shares across 17 biological categories (n indicates the number of questions). VERIPHYT’s strict win rate exceeded 50% in all 17 categories. (B) Task completion on 47 questions. Claude Sonnet 5.5 compared the answers in both orders. (i) VERIPHYT won 73 of 94 verdicts (77.66%), PlantScience.ai won 17 (18.09%) and four were ties (4.26%). (ii) Task completion by answer order. (iii) Task completion by question category. In both panels, win rates include ties in the denominator.

As shown in Figure 3A(iii), VERIPHYT’s win rate was highest for factuality (82.4%), followed by accuracy (67.9%, 927 of 1,366 judgments), relevance (59.4%) and comprehensiveness (52.9%). Answer position also mattered. VERIPHYT won 72.5% of judgments when presented first and 58.8% when presented second (Figure 3A(iv)). Its win rate exceeded 50% in all 17 categories. It was 53.5% for taxon questions (54 questions) and 77.9% for molecular function (17 questions). The 75.0% rate for data measurement represents just two questions and 16 judgments (Figure 3A(v)).

PlantScience.ai was particularly effective at placing taxa and chemical entities in a broader biological context. Its definitions linked organisms to their habitats and compounds to their biological roles and applications. This breadth may reflect how PlantScience.ai combines findings from multiple publications into entity descriptions and retrieves related information from its knowledge graph (Yu et al., 2026)↗.

We also assessed task completion on 47 questions from the VERIPHYT interface, ranging from identifying individual genes to tracing connections among several genes. Of 94 verdicts, VERIPHYT won 73 (77.66%), PlantScience.ai won 17 and four were ties (Figure 3B(i)). The verdict was the same in both answer orders for 46 of 47 questions (Figure 3B(ii)). VERIPHYT won in both orders for all seven sequence and domain questions. For literature evidence, each system won six verdicts and four were ties (Figure 3B(iii)).

VERIPHYT’s results tables showed how individual candidates met multiple search criteria (Table S3, Q23 and Q35). For example, VERIPHYT combined predicted Gene Ontology annotations with Pfam records to identify candidate *Arabidopsis* plasma membrane proteins with both leucine-rich repeats and a kinase domain. PlantScience.ai grouped selected receptors by function without reporting domain positions. In a search for neighbors shared by at least two of four genes, VERIPHYT listed the query genes linked to each neighbor. VERIPHYT linked BIN2 to BRI1, BSK1 and BZR1, whereas PlantScience.ai reported a link only to BZR1.

In a separate comparison, the query ‘List all proteins localizing to plasma membrane’ retrieved >3000 gene/protein entities (of which >800 had clear gene identifiers) in VERIPHYT, but only a handful of genes were found by PlantScience.ai, highlighting a limitation of current Graph Retrieval-Augmented Generation approaches.

### Candidate gene annotation

Beyond open-ended literature questions, VERIPHYT links its knowledge graph directly to protein domain, gene family and Gene Ontology annotations so biologists can move rapidly between sequences, gene lists and published experiments (Table 1). Searching a single gene identifier, hormone or metabolite, such as *BAK1* or proline, returns an immediate cited profile combining functional classifications, protein domain maps, predicted GO roles and top experimental partners. Researchers starting from an uncharacterized coding DNA or protein sequence can paste it directly into the chat to identify matching *Arabidopsis* loci, map conserved protein domains and jump straight to published interactions. Identifying plasma-membrane kinases requires information on both subcellular localization and protein domain composition, which VERIPHYT obtains from Gene Ontology and Pfam, respectively. Users can also intersect cellular locations or biological processes with protein architectures to isolate complete functional cohorts, for example retrieving all 285 *Arabidopsis* plasma-membrane catalytic kinases (including 81 leucine-rich repeat receptor kinases) or 48 defense-associated WRKY transcription factors, organized into 36 domain-defined plant gene families (Figure 4A).

**Figure 4.**
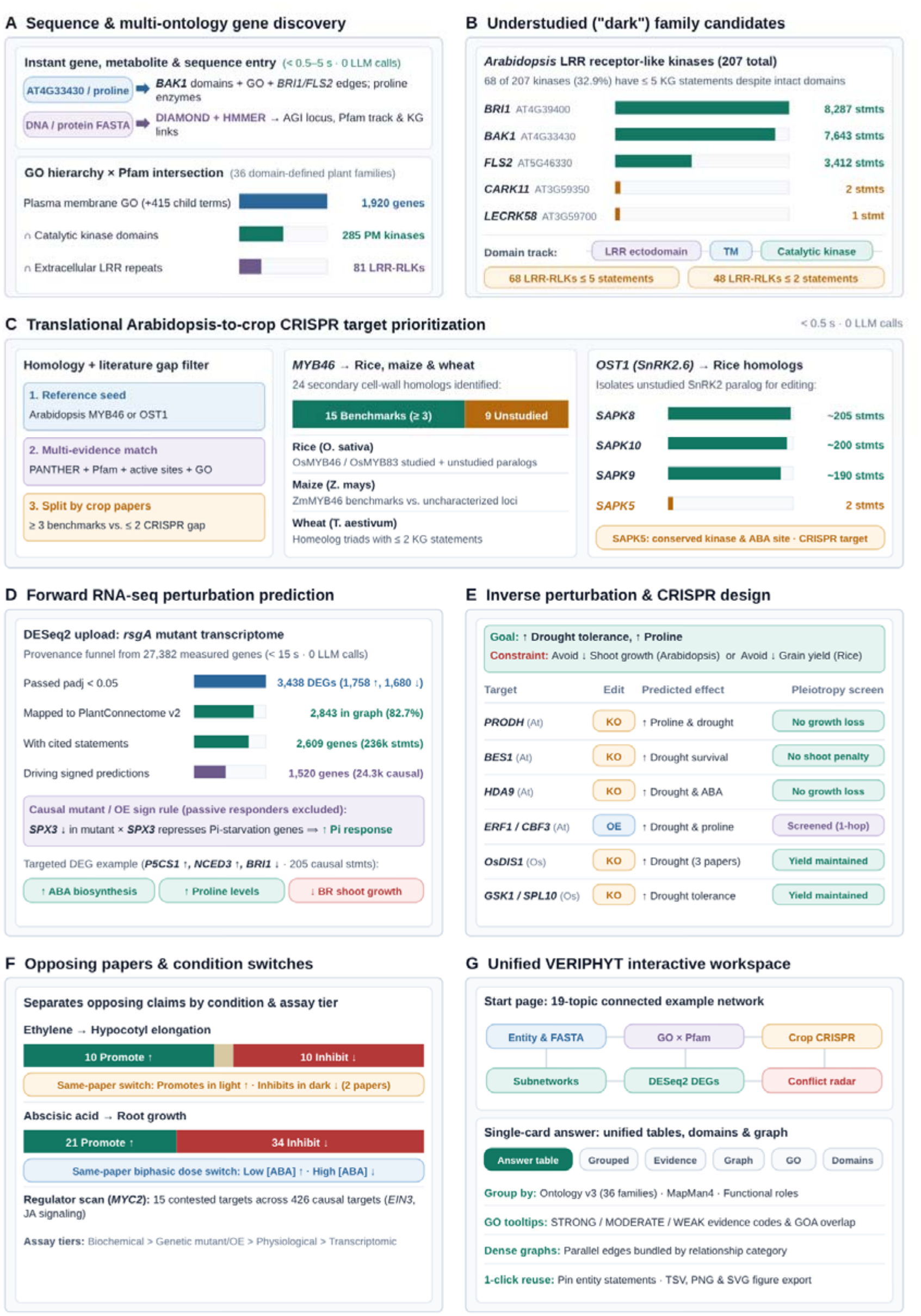
Candidate gene discovery, causal perturbation design and conflict resolution in VERIPHYT. (A) Sequence and multi-ontology discovery. Bare identifiers, metabolites, or pasted FASTA sequences return instant domain, GO, and interaction profiles (top), while intersecting GO hierarchies (including child terms) with Pfam signatures isolates complete cohorts across 36 plant gene families (bottom; 285 Arabidopsis plasma-membrane kinases and 81 LRR-RLKs). (B) Understudied (“dark proteome”) prioritization across 207 Arabidopsis LRR-RLKs, contrasting heavily cited receptors (BRI1, BAK1, FLS2; green) against intact-domain paralogs with <= 5 KG statements (68 kinases, amber; 48 with <= 2). (C) Translational Arabidopsis-to-crop prioritization. Projecting seed regulators across PANTHER clades, Pfam domains, active sites, and GO terms splits crop homologs into characterized benchmarks (>= 3 statements, green) and unstudied CRISPR candidates (<= 2 statements, amber), illustrated for MYB46 across cereals (9 unstudied of 24) and OST1 in rice (SAPK5, 2 statements vs. ∼200 for SAPK8 to SAPK10). (D) Forward transcriptome prediction. Uploading an Arabidopsis *rsgA* mutant DESeq2 table (Janowski et al., 2018)↗ maps 3,438 DEGs (padj < 0.05) through a four-step provenance funnel to 1,520 causal genes (24,342 signed mutant/overexpression statements), multiplying perturbation polarity by fold-change direction (callout: SPX3 downregulation predicts phosphate-response activation) to forecast pathway and metabolite shifts. (E) Inverse perturbation design ranking single-gene knockouts (KO, amber) and overexpressors (OE, blue) for target trait goals (higher drought tolerance and proline) while screening one-hop causal neighborhoods against growth or grain-yield penalties. (F) Literature conflict resolution tallying promoting (green) versus inhibiting (red) papers, surfacing within-paper condition switches (light-versus-dark ethylene effects on hypocotyls; biphasic ABA dose effects on roots), contested regulator targets (MYC2), and assay-strength tiers. (G) Interactive web workspace combining a 19-topic start-page example map (top) with unified answer cards housing filterable tables, GO and MapMan groupings, GO grade tooltips, bundled graphs, and TSV/PNG/SVG exports (bottom)

**Table 1.** Biological discovery, perturbation and conflict-resolution workflows in VERIPHYT.

| **Biological task** | **Information combined** | **Representative question** | **Example output** |
|---|---|---|---|
| Instant gene, locus or metabolite profile | Definitions, Ontology v3, MapMan4, Pfam domains, GO terms and cited graph edges | AT4G33430 or proline | Resolves *BAK1* domain map, GO signaling roles and cited *BRI1*/*FLS2*/*BIK1* interactions; summarizes proline metabolism (*P5CS*, *ProDH*, *AtProT2*) |
| DNA or protein sequence lookup | Local protein/translated-DNA alignment, Pfam domain scan and graph gene links | Paste uncharacterized coding DNA or protein FASTA | Identifies matching *Arabidopsis* loci, maps conserved domain coordinates and links to published graph entities |
| Location or process x domain filtering | GO hierarchy (with child terms), Pfam domains and 36 domain-defined plant families | Which plasma membrane proteins in *Arabidopsis* contain a kinase domain? | 285 plasma-membrane catalytic kinases (81 carrying LRR + kinase domains); 48 defense-response WRKY factors |
| Understudied ("dark") candidate hunting & clade synthesis | Sequence-verified domains, GO support, PANTHER clades and per-gene graph statement counts | Which LRR-kinases in *Arabidopsis* are understudied? | 68 of 207 LRR-RLKs with <= 5 statements (48 with <= 2) vs. *BRI1* (8,287) and *BAK1* (7,643); clade summaries across up to 1,183 species |
| Translational *Arabidopsis*-to-crop prioritization | Shared PANTHER/InterPro clades, domain architecture, active sites, GO roles and paper counts | Transfer *Arabidopsis MYB46* to rice, maize and wheat | Separates 9 unstudied cereal CRISPR candidates (<= 2 statements) from 15 characterized benchmarks; isolates rice *SAPK5* (2) from *SAPK8–10* (~200 each) |
| Transcriptome (DESeq2) effect prediction | Uploaded fold changes and signed mutant/overexpression causal statements | Upload *rsgA* mutant DESeq2 table (Janowski et al., 2018)↗ (3,438 DEGs at adjusted *p* < 0.05) | Aggregates 24,342 directional causal statements from 1,520 genes to predict trait and metabolite shifts with a 4-step provenance funnel |
| Inverse CRISPR knockout / overexpressor design | Signed mutant/overexpression causal statements and 1-hop pleiotropy screen | Desired: up drought tolerance, up proline. Avoid: down shoot growth | Ranks *Arabidopsis* knockouts (*PRODH*, *BES1*, *HDA9*) and overexpressors (*ERF1*, *CBF3*); identifies yield-safe rice drought knockouts (*OsDIS1*, *GSK1*, *SPL10*) |
| Literature conflict & condition-switch analysis | Promoting, inhibiting and null statements stratified by assay tier and growth context | Why do papers disagree on how ethylene affects hypocotyl elongation? | Contrasts 10 promoting vs. 10 inhibiting papers and flags single-paper light/dark switches; detects biphasic ABA x root dose switches |
| Multi-gene pathway & shared-neighbor subnetworks | Canonical gene-accession graph neighborhoods and LLM-verified connecting paths | Connect *BRI1*, *BAK1*, *BSK1* and *BZR1* (or shared by at least 2) | Verified brassinosteroid signaling chains, 224 shared neighbors connected to >= 2 inputs and partial-overlap subset reruns |

Cross-referencing these sequence- and GO-defined cohorts against per-gene statement counts exposes strong candidates that remain experimentally understudied: across 207 *Arabidopsis* LRR receptor-like kinases, *BRI1* and *BAK1* exceed 7,600 statements each, whereas 68 family members with intact receptor-kinase architectures appear in five or fewer statements (Figure 4B). Projecting characterized *Arabidopsis* regulators into crops across shared gene families, domain architectures, catalytic sites and GO roles similarly separates characterized benchmarks from unstudied genome-editing targets, distinguishing 15 characterized secondary cell-wall homologs of *MYB46* from nine unstudied candidates across rice, maize and wheat and isolating rice *SAPK5* (Liu et al., 2024b)↗ (two statements in the graph) from *SAPK8*, *SAPK9* and *SAPK10* (roughly 200 statements each; Figure 4C).

### Transcriptome interpretation and perturbation design and interpretation

Because our knowledge graph captures the effects of mutant and overexpression phenotypes, VERIPHYT can interpret differential gene expression from causal literature evidence rather than static category enrichment alone (Figure 4D). Excluding passive stress-response mentions, VERIPHYT combines mutant and overexpression polarity with each gene’s fold-change direction: for example, down-regulation of *SPX3*, a known repressor of phosphate-starvation genes (Duan et al., 2008)↗, predicts increased phosphate-starvation signaling. Uploading a DESeq2 differential-expression table from an *Arabidopsis rsgA* mutant (3,438 genes in our reanalysis of Supplemental Table S4 at adjusted *p* < 0.05) (Janowski et al., 2018)↗ mapped 2,843 genes to the graph and combined 24,342 directional mutant and overexpression statements across 1,520 genes to predict downstream pathway and metabolite shifts, accompanied by concordant versus opposing paper counts and a four-step provenance summary.

Genetic perturbations that improve drought tolerance may also adversely affect growth (Kasuga et al., 1999)↗ or yield (Oh et al., 2009)↗. Running the same causal rules in reverse ranks single-gene knockouts and overexpressors for desired trait combinations while screening one-hop causal profiles of the highest-ranked candidates against pleiotropic penalties: requesting higher drought tolerance and proline accumulation in *Arabidopsis* without reduced shoot growth surfaces candidate knockouts (*PRODH*, *BES1*, *HDA9*) and overexpressors (*ERF1*, *CBF3*), whereas requesting drought-tolerant rice knockouts without grain-yield loss identifies *OsDIS1*, *GSK1* and *SPL10* (Figure 4E).

When published studies disagree, VERIPHYT separates promoting, inhibiting and null findings by experimental assay tier and growth condition rather than collapsing them into a single consensus statement. For example, it highlights single-paper light-versus-dark switches in ethylene control of hypocotyl elongation (Zhong et al., 2012)↗ and concentration-dependent switches in abscisic acid control of root growth (Li et al., 2017)↗, and scans all 426 causal targets of *MYC2* in *Arabidopsis* to isolate 15 contested downstream targets (Figure 4F).

To make these workflows accessible without specialized query syntax, the start page presents an interactive 19-topic map of connected biological examples, and gene inventories, homolog comparisons, perturbation designs and conflicting studies open directly as filterable tables alongside synchronized network graphs, domain maps and GO annotations inside each answer card (Figure 4G).

## Discussion

VERIPHYT shifts plant literature mining from ad hoc text lookup toward comprehensive gene annotation, complete inventory retrieval and causal experimental design. Linking 14.5 million passage-grounded statements to canonical gene identifiers enabled systematic functional inference across the plant kingdom, yielding 1.17 million literature-supported GO assignments for 51,754 genes across 1,183 species. Because more than two-fifths of these assignments annotate genes that lacked curated experimental GO records, this resource roughly triples the the number of plant proteins with literature-linked GO annotation while keeping every predicted term traceable to its supporting articles and evidence grade, in particular for non-model plants and major crops.

Comparing VERIPHYT’s architecture with existing plant knowledge bases and conversational agents such as PlantConnectome v1 (Lim et al., 2025)↗, KnetMiner (Hassani-Pak et al., 2021)↗, PlantGPT (Zhang et al., 2025)↗, SeedLLM·Rice (Yang et al., 2025)↗ and PlantScience.ai (Yu et al., 2026)↗ highlights how VERIPHYT combines agentic GraphRAG (Peng et al., 2026)↗ with deterministic query execution across knowledge graphs and biological annotation databases to address complex biological questions involving multiple selection criteria. Free-text generation excels at summarizing individual concepts, yet biologists asking multi-criterion questions, such as identifying all hormone-responsive transcription factors regulating a specialized metabolic pathway or all proteins sharing an organelle location and catalytic domain, need complete, reproducible candidate sets rather than a few illustrative examples. By executing structured graph joins and ontology intersections deterministically and presenting results directly as filterable tables linked to domain maps and network graphs, VERIPHYT ensures complete recall over the indexed data without list truncation or fabricated citations, and exposes “dark proteome” genes and unstudied crop orthologs that conventional literature searches bury beneath famous hubs.

Exploiting the causal direction of genetic perturbations further connects published literature to genome-wide experiments. Propagating signed loss-of-function and gain-of-function phenotypes (Krämer et al., 2014)↗ across DESeq2 uploads translates expression changes into directional predictions of altered pathways, hormones and metabolites, while inverting those same rules lets researchers work backward from desired multi-trait outcomes to candidate CRISPR knockouts and overexpressors screened against pleiotropic growth or yield penalties. Complementing these causal tools, condition-switch conflict analysis treats opposing reports as biological signal rather than noise, separating light-versus-dark, dose-dependent and organ-specific switches alongside experimental assay tiers.

Several limitations should inform biological interpretation. First, although more than half of indexed articles contributed full-text sections, paywalled publications are represented by abstracts alone and supplementary spreadsheets are not parsed, so low statement counts for an understudied gene or crop homolog reflect sparse coverage in the indexed corpus rather than certainty that no study exists. The same distinction applies to the 96 of 683 definition questions for which VERIPHYT reported that the retrieved evidence was insufficient to support an answer. The judge favored these abstentions in 117 of 768 judgments, 112 of them for factuality or accuracy (Table S2). This pattern suggests that the judge sometimes gave VERIPHYT credit for acknowledging uncertainty and avoiding unsupported claims. Second, in thousand-gene transcriptome uploads, intensively studied hubs such as flowering time and abscisic acid signaling accumulate more supporting papers than specialized pathways; fold-change filtering partially offsets this skew, and statistical enrichment normalized against the measured transcriptome background is a clear next step. Integrating continuous literature ingestion with quantitative expression atlases, single-cell profiles and natural variation (GWAS and QTL) catalogs will further tighten the loop between sequence, transcriptome and causal literature evidence across crops.

## Methods

An overview of data sources, models and algorithms is provided below; full methodological protocols, prompt iterations, model hyper-parameters, database schemas and statistical procedures are detailed in Supplemental Methods. Claude Code (Anthropic), Codex (OpenAI) and Antigravity (Google) assisted with writing analysis code, drafting the text and suggesting improvements to the knowledge graph tools. The authors reviewed and tested all code, approved every edit, and take full responsibility for the content of this work.

### Knowledge-graph construction and entity resolution

Open-access full-text articles from 16 plant-specific journals and plant-filtered articles from 15 broad-scope journals were combined with PubMed and PubMed Central records (Figure S2A–C). We matched 108,999 source files to 107,960 distinct papers (Figure S2D) and divided the files into 274,472 sections (Figure 1B, step 1). We preserved the section hierarchy in JSON (Figure S2A, steps 3 and 6; Supplemental Methods). Extraction models and section formats were benchmarked against a human-curated reference graph of 1,557 triples from four plant papers, and iterative Claude Code prompt tuning with GPT-5.1 scoring was used to optimize Claude Haiku 4.5 for corpus-wide extraction (Figures 1A and S1; Supplemental Methods). Across the corpus, 14,514,107 passage-linked statements were normalized by deterministic rules, weighted OpenAI (OpenAI, 2024)↗ and SapBERT (Liu et al., 2021)↗ FAISS embeddings (Johnson et al., 2021; Douze et al., 2026)↗↗, QLoRA-fine-tuned Qwen3-4B and Qwen3-14B partitioning models (Qwen Team, 2025)↗ (Dettmers et al., 2023)↗ and gene-locus purity guardrails into 12,298,164 canonical entities and 2,262,147 relationship phrases (Figure S3; Supplemental Methods).

### Gene identification and Gene Ontology annotation

Gene mentions in the KG statements from 107,864 papers were matched to a plant gene index built from UniProt (The UniProt Consortium, 2025)↗, NCBI Gene (Brown et al., 2015)↗ and eight plant or species-specific databases (supplemental methods), using exact matches of the whole name, ignoring case and punctuation. For each mention in each paper, a fine-tuned Qwen3.5-9B model (the Gene Identity Model) (Qwen Team, 2026)↗ selected the correct gene or genes among up to 20 candidates, based on up to six of its KG statements, the organism studied, and the paper title. The KG statements of each gene were then pooled across papers and matched to GO terms (Ashburner et al., 2000; The Gene Ontology Consortium, 2026)↗↗ using either exact or fuzzy word-matching, or cosine-similarity between BioSimCSE-BioLinkBERT embeddings (Kanakarajan et al., 2022)↗ of the statements. A second fine-tuned Qwen3.5-9B model (the GO Annotator Model) accepted or rejected the matched terms, cited the supporting statements and graded the evidence as strong, moderate or weak, which gave 1,172,373 distinct gene–GO pairs across 51,754 genes in 1,183 species. Both models were fine-tuned with DoRA (Liu et al., 2024a)↗ on the LUMI supercomputer, using questions labeled by Claude Sonnet 5 and Claude Opus 5 (gene identity) or Claude Opus 5.5 (GO terms). On held-out papers, we measured exact agreement with reference gene labels and recovery of curated UniProt-GOA annotations (IDA, IMP, IPI, IGI and TAS) (Huntley et al., 2015)↗ by the same or a more specific term. Claude Opus 5 and Claude Sonnet 5 also assessed 3,090 sampled gene–GO pairs without seeing the grade, serving as a blind judge of quality and reliability of the model decisions based on the KG-supported evidence (Figures 1F,G and S4; Supplemental Methods).

### Conversational retrieval, specialist lookups and sequence search

Queries are routed first through an ordered cascade of fail-closed deterministic handlers over read-only SQLite annotation stores (GO, Pfam, InterPro, PANTHER and cited definitions) and B-tree-indexed Neo4j records before invoking multi-step ReAct (Yao et al., 2023)↗ or LangGraph graph and Milvus vector retrieval with pure-gene accession anchoring and two-stage hub-factored relevance verification (Figure 2; Supplemental Methods). Deterministic routes assemble bare entity or identifier profiles, align pasted nucleotide or protein sequences using DIAMOND (Buchfink et al., 2021)↗ and HMMER (Eddy, 2011)↗, classify 36 Pfam/InterPro sequence-signature plant gene families alongside MapMan4 (Schwacke et al., 2019)↗ bins, intersect GO descendant hierarchies with protein domains, rank sparsely cited (“dark proteome”) candidates and score translational *Arabidopsis*-to-crop homologs partitioned into unstudied CRISPR candidates (<= 2 graph statements) and characterized benchmarks (>= 3 statements; Supplemental Methods).

### Causal perturbation reasoning, benchmark evaluation and web platform

Forward differential-expression prediction parses .csv, .tsv and .xlsx tables (up to 5,000 *Arabidopsis* AGI loci) in the browser, filters out passive responder mentions and combines loss-of-function (-1) or gain-of-function (+1) subject polarity with relationship sign and fold-change direction over cached per-gene causal statements to predict downstream shifts; running these signed rules in reverse ranks single-gene knockouts and overexpressors for target traits while screening one-hop causal neighborhoods for pleiotropic penalties, and the contradiction route stratifies promoting, inhibiting and null publications by assay tier and within-paper condition switches (Supplemental Methods). Blinded pairwise evaluation against published PlantScience.ai answers across 683 screened definition questions was performed in both presentation orders (5,464 judgments) by Claude Haiku 5.5 using the four criteria (Yu et al., 2026)↗ (Figure 3A(iii)). We estimated the 95% confidence interval from 5,000 question-level bootstrap resamples (Figure 3A(i) and Supplemental Methods). Claude Sonnet 5.5 assessed task completion on 47 questions in both presentation orders (94 verdicts, Figure 3B(i)). For both benchmarks, we calculated the win rate as 100 times the number of wins divided by the total number of wins, losses and ties. The VERIPHYT web platform (https://veriphyt.connectome.tools/) is implemented in FastAPI, Neo4j, Milvus, SQLite and React/TypeScript (Supplemental Methods).

## Data and code availability

The live VERIPHYT web platform is publicly accessible at https://veriphyt.connectome.tools/. Source code for the VERIPHYT web application and retrieval engine, the PlantConnectome v2 knowledge graph, Gene Ontology annotation release and extraction prompts are being deposited in public repositories [GitHub release tag and Zenodo DOI to be inserted prior to publication]. The benchmark questions, chatbot responses and evaluation results are provided in Tables S2 and S3 and the accompanying ZIP archive.

## Acknowledgments

We would like to thank the members of the Mutwil lab for providing helpful comments during the development of VERIPHYT. M.I would also like to thank Assoc. Prof. Guillaume Thibault for administrative help in his PhD candidature.

We acknowledge The Danish e-infrastructure Consortium (DeiC, Denmark) for awarding this project access to the LUMI supercomputer, owned by the EuroHPC Joint Undertaking, hosted by CSC (Finland) and the LUMI consortium through the DeiC and the University of Copenhagen, Denmark.

## Author contributions

M.M. conceived and supervised the project. M.I. developed the web scrapers and pipelines for literature collection and article extraction, constructed the gold-standard knowledge graph, and optimized the extraction prompt. M.I. also developed and executed the entity and relationship resolution pipeline, built the VERIPHYT database and agentic hybrid RAG-based retrieval system, developed and optimized the web platform for scalability and speed, and performed the benchmarking analyses. M.H.M. developed the Gene Ontology annotation pipeline. S.C.L. designed the initial prompt for knowledge graph construction. D.X. and E.K. contributed to beta testing and provided feedback to improve the robustness of the chatbot. M.M. developed the gene perturbation pipeline, ontology- and MapMan-based grouping methods, and web workbench tools. M.I., M.H.M and M.M. wrote the manuscript with input from all authors. All authors read and approved the final manuscript.

