## Supplemental methods for "VERIPHYT unifies plant literature, ontologies and causal reasoning for gene discovery and perturbation design"

### Supplemental Information

#### Construction of PlantConnectome v2

##### *Collection and parsing of articles*

We screened issue lists from 16 plant-specific journals for open-access articles. For 15 broad-scope journals, we searched PubMed using the names and aliases of approximately 28,000 *Arabidopsis thaliana* genes to identify plant articles (Figure S2A, step 1). We retrieved all available open-access full texts from the plant-specific journals and the plant articles identified in the broad-scope journals (Figure S2A, step 2). Publisher-specific scrapers used the Zyte and ZenRows APIs to retrieve HTML. If retrieval failed, we used XML from PubMed Central where available. The parsers extracted metadata, abstracts, sections, figures and tables and linked inline citation markers to reference records (Figure S2A, steps 3–4). We checked titles, DOIs and citation markers against the source pages so readers could trace each extracted claim to the article and its references (Figure S2A, step 5). We stored each article in a common JSON format that preserved the section hierarchy and inline citations. We also saved article identifiers and collection progress so interrupted runs could resume (Figure S2A, step 6).

The same paper could appear in multiple collection routes (Figure S2A). Counting titles within each journal yielded 59,650 publisher records from plant-specific journals and 3,078 from broad-scope journals (Figure S2B,C). We matched source files using normalized DOIs and compatible PubMed or PubMed Central (PMC) identifiers where available. We assigned each paper to a single route, giving priority to the publisher collection, followed by PMC full texts, PubMed abstracts and other PMC abstracts (Figure S2D).

##### *Curation of the reference knowledge graph*

We built a reference knowledge graph from papers on citrus (Chen et al., 2024)↗, *Arabidopsis* (Bringmann et al., 2012)↗, papaya (Fu et al., 2017)↗ and tomato (Schrager-Lavelle et al., 2019)↗, each published in a different journal (Figure S1A).

GPT-5.1 proposed source–relationship–target triples from the Abstract, Introduction, Results and Discussion of each paper. We excluded Methods sections to limit extraction costs in this benchmark. A curator checked the triples against the source text, corrected errors, removed unsupported statements and added missing relationships. Some findings recur across sections, for example in both the abstract and discussion, and a few occur twice within a section. We retained every row for scoring, including 32 exact repeats beyond the 1,525 distinct source–relationship–target triples.

##### ***Comparison of extraction models and input formats***

We compared ten language models in twelve configurations. We tested three input formats: matching sections pooled across the four papers (four requests), individual sections from individual papers (16 requests), and all four retained sections from each paper together (four requests). We repeated each configuration and format five times. We used semantic matches recorded in the benchmark, allowing paraphrases that preserved direction, causal meaning and qualifications. Matches could be many-to-many. A true positive (TP) was a curated row with at least one match. An unmatched curated row counted as a false negative (FN), and a predicted triple with no match counted as a false positive (FP). Precision was $TP/(TP + FP)$, recall was $TP/(TP + FN)$ and F1 was their harmonic mean. Each repeat had up to four score records, one per section type or whole paper. For individually submitted sections, each section-type score already combined the four papers. Partially failed repeats used the available scores and are marked in Figure S1C. The overall F1 in Figure S1D,E gives equal weight to the five repeat means and three formats. Figure S1D estimates ten-paper batch costs at historical rates, while Figure S1E reports mean runtime from the four-paper benchmark.

##### ***Iterative prompt refinement***

Claude Code agents revised the extraction prompt after comparing Haiku's output with the curated rows. GPT-5.1, with high reasoning effort, judged semantic matches. Separate checks tested category labels, gene identifiers, definition length and other schema rules. To qualify for selection, a prompt had to violate each rule in fewer than 5% of extracted rows. We repeated extraction with the selected prompt five times on the same reference texts and report the mean F1 and its standard deviation (Figure 1A).

##### ***Resolution of entity names and relationship phrases***

To handle lexical heterogeneity across 14.5 million extracted statements, we combined deterministic normalization with dense vector retrieval and fine-tuned partitioning models. Deterministic rules applied Unicode NFKC normalization and standardized whitespace, punctuation and selected surface variants. Gene-locus anchors were considered alongside surrounding terms and modifiers to distinguish a gene from references to its activity, mutation or overexpression. Reordered surrounding terms and scoped Greek-letter transliterations provided further matches.

We retrieved candidate matches by embedding names with text-embedding-3-large (OpenAI, 2024)↗ and SapBERT (Liu et al., 2021)↗. We combined OpenAI name embeddings (weight 0.55), SapBERT name embeddings (0.25) and OpenAI definition embeddings (0.20). The definitions were drawn from up to three distinct descriptions in the source papers; when no definition was available, this channel used the name vector. We searched these vectors with a GPU-IVFPQ index in FAISS (Johnson et al., 2021)↗, returning up to 200 neighbors per name per channel, and recomputed exact cosine similarity from the stored embedding vectors before applying weighted score fusion. The three searches produced a union of 431,399,542 candidate pairs. After screening conflicts in numbers, Roman numerals and Greek letters, links joined pairs established by deterministic rules or retained at a weighted similarity score of 0.78 or higher (Figure S3B). Connected-component clustering with a hub degree cap of 200 and recursive splitting of groups larger than 50 names yielded 1,150,388 candidate groups containing 4,665,837 strings.

We trained Qwen3-4B to partition candidate entity names and Qwen3-14B to partition relationship phrases (Qwen Team, 2025)↗ (Figure S3A, step 4), each using a separate QLoRA adapter (Hu et al., 2022)↗ and 4-bit NF4 quantization

(Dettmers et al., 2023)↗. Claude Sonnet 4.6 labeled 8,000 candidate groups per task through the Batch API, with Claude Haiku 4.5 as a fallback for refusals, retaining 7,859 valid entity groups (7,073 training, 786 validation) and 7,851 valid relationship groups (7,066 training, 785 validation; 5,252 groups of at most ten phrases used for production training across three epochs). Two independent Claude Opus 4.6 passes labeled 915 sample pairs, agreeing on 861 pairs used for evaluation (Figure S3C). Post-model guardrail checks covering incompatible gene loci, species context, paralog markers and numerical distinctions could reject an edge or split a group without introducing new merges; the gene-code purity gate rejected 547 proposed edges and split 63 groups (Figure S3A, step 5).

#### Annotation of the knowledge graph with gene identities

We built the plant gene index from the plant records of two general databases, UniProt (The UniProt Consortium, 2025)↗ and NCBI Gene (Brown et al., 2015)↗, using NCBI Taxonomy (Schoch et al., 2020)↗. Names and locus identifiers were added from Ensembl Plants (Yates et al., 2022)↗, Gramene (Tello-Ruiz et al., 2021)↗, Oryzabase (Kurata and Yamazaki, 2006)↗, RAP-DB (Sakai et al., 2013)↗, funRiceGenes (Yao et al., 2018)↗, TAIR (Reiser et al., 2024)↗, MaizeGDB (Portwood et al., 2019)↗ and the Sol Genomics Network (Fernandez-Pozo et al., 2015)↗, and PANTHER families (Thomas et al., 2022)↗ from UniProt and InterPro (Blum et al., 2025)↗.

Papers were assigned to training (80 %), validation (10 %) and test (10 %) by a seeded hash of the paper identity, after papers carrying several identifiers (for example PMID and DOI) had been merged. Every mention, gene link, question and annotation inherits the split of its papers, evidence is pooled for a gene within one split only, and the same assignment was used for both models and for all evaluations. The 67,732 papers behind gene-linked rows fall into 54,192 training, 6,790 validation and 6,750 test papers. We split by paper, not by gene, because genes are connected through shared papers, so a gene-level split would have discarded most of the data. A paper split prevents text from a test paper from being seen in training, but it does not prevent a test gene from appearing in training through other papers. For the agreement with Claude Opus

5.5, we therefore drew the 1,453 validation questions only from genes and papers absent from the training questions, and excluded 100 test genes used for checkpoint comparison. To train a more robust gene-identity model, we used stratified sampling of train and test questions to include a larger number of difficult cases compared to the dataset distribution, such KG-entries containing multiple genes, gene-family mentions, aliases occurring for multiple genes in the same species, and duplicated loci.

Each question covered one gene-mention in one paper and was answered independently. Names were matched ignoring case, accents and punctuation, first as whole names, then as names in parentheses and then as single words, stopping at the first step with a match. Of 3,744,530 mentions, 3,103,624 had a match. The Gene Identity Model compared up to 20 candidates together and selected one or more genes, none (NONE), or other names to search for (QUERY). The QUERY option allows the model to query the plant gene index more specifically, for example by overriding the initial species assigned by the KG for complex statements, or by querying for alternate spellings of the gene name. For the 85,799 mentions answered with QUERY, we reran the updated plant gene index query allowing near spellings with Jaro-Winkler similarity (Jaro, 1989; Winkler, 1990)↗↗ of at least 0.90 (Figure S4A).

We fine-tuned Qwen3.5-9B (Qwen Team, 2026)↗ using a DoRA adapter (rank 32, alpha 64) (Liu et al., 2024a)↗ in 16-bit precision for three epochs, with a peak learning rate of $2 \times 10^{-4}$ and an effective batch size of 16. Two Claude Sonnet 5 passes labeled the questions and Claude Opus 5 resolved disagreements, with 37,524 questions for training and 2,876 for validation. Papers were split 80/10/10 into training, validation and test sets. Training and large-scale inference with vLLM (Kwon et al., 2023)↗ were done on LUMI, on AMD MI250x GPUs.

#### Annotation of the knowledge graph with GO terms

We pooled the KG statements of each gene across papers and matched them to GO terms (release 2026-03-25) (Carbon and Mungall, 2026)↗, using either lexical or semantic matching. Lexical matching was done either exact word matching of the KG statement with GO names or synonyms, partial word matching where at least half of their words match a GO name (Jaccard index of at least 0.50), and fuzzy word matching removing pre- and suffixes and alternate spellings. Semantic matching used the cosine similarity of BioSimCSE-BioLinkBERT embeddings (Kanakarajan et al., 2022)↗, with a threshold of 0.50 for single texts and 0.40 for the mean of all texts of a gene.

When assembling the query for the GO Annotator Model, we build gene dossiers containing one gene and one GO aspect, and assess a candidate term together with its ancestors and up to eight child terms, with up to six KG statements per term. In one answer, the GO Annotator Model accepted the most specific supported terms, cited the supporting statements and graded the evidence as strong, moderate or weak based on experimental support (STRONG: an experiment on the gene directly shows the term; MODERATE: an author statement or an experiment that only implies it; WEAK: family similarity, definition-only or ambiguous support). Questions were answered independently, but parents of rejected candidates were assessed in follow-up questions. Of 17,068,596 questions, 489,122 had no statement to cite and were rejected automatically. A gene–GO pair was kept when it was accepted in at least one question, with its best grade (Figure S4B). Rule-based screens, internal manual review and a blind reading by two language-model readers (Claude Opus 5 and Sonnet 5) marked 16,514 of the 1,172,373 pairs (1.4%) as excluded in the released tables, mainly annotations whose written reasons deny the assigned term, complexes that no plant protein carries in UniProt-GOA, and transcription-factor or ubiquitin-ligase-complex terms on genes without the matching domain, leaving 1,155,859 pairs on 51,349 genes. Counts in the text and figures are given before exclusion. The model was fine-tuned with the same settings and paper split on 22,781 questions labeled by Claude Opus 5.5, with 1,808 questions for validation. For the GO model the train and test split were balanced over assign and reject outcomes, GO depth and the side of the gene (i.e. source or target in the KG relationship), with at most ten examples per GO term.

#### Evaluation of the knowledge graph annotations

Gene identities were evaluated on 5,653 mentions from test papers, labeled in the same way as the training questions. An answer was correct when it contained exactly the same genes (Figure S4C). GO annotations were evaluated against 3,151 curated UniProt-GOA terms (release 2026_02, evidence codes IDA, IMP, IPI, IGI and TAS) (Huntley et al., 2015)↗, for which the supporting paper was a test paper that occurred in the questions of the same gene. A term was recovered when the same or a more specific term was assigned from test papers (Figures 1G and S4D). We excluded 656 test questions citing papers that were also found in the training set. Agreement with Claude Opus 5.5 was measured on 1,453 validation questions that share no annotated genes or papers with the training questions (Figure S4E).

Annotations from test papers were compared with all UniProt-GOA terms of the same gene (Figure S4F), and all gene–GO pairs with its experimental annotations in the same aspect (Figure S4G). Papers with existing annotations were counted by matching PubMed identifiers to the references of UniProt-GOA annotations of plant proteins. Claude Opus 5 and Claude Sonnet 5 independently assessed 3,090 pairs, sampled by GO aspect, evidence grade and novelty, from up to eight of the cited statements. They did not see the grade, the reasoning of the GO Annotator Model or existing curation. Percentages were weighted to represent the full annotation set (Figure S4H). Confidence intervals were obtained by resampling papers (gene identity), genes (GO terms) or pairs (language model assessment).

#### Conversational retrieval, multi-hop verification and model routes

For open-ended relationship queries (Figure 2A), the ReAct (Yao et al., 2023)↗ or LangGraph (The LangChain Team, 2024)↗ engine extracts entities, requested classes and relationship cues, resolves aliases and retrieves matching nodes and edges from Neo4j via Cypher (Francis et al., 2018)↗, invoking Milvus vector similarity search (Wang et al., 2021)↗ when lexical matching returns no hits or when requested. When a query term resolves unambiguously to a single canonical gene identifier (excluding mutant alleles, multi-gene complexes and gene-family phrases), node matching restricts starting anchors to pure single-gene :Entity nodes carrying that accession plus exact symbol and locus aliases (PB_GENE_PURE_ANCHORS), while generic framing phrases such as "signaling subnetwork" are stripped prior to multi-hop planning. During multi-constraint joins, neighboring triples are fetched per constraint and intersected by canonical gene accession (PB_MULTIHOP_GENE_ACC), conflicting experimental species are filtered prior to language-model review and step edges are verified in a two-stage hub-factored prompt context, reducing starting candidate nodes on a four-gene *Arabidopsis* brassinosteroid query (*BRI1*, *BAK1*, *BSK1* and *BZR1*) 99-fold (from 21,010 text matches to 212 gene nodes) and cutting chain-verification language-model cost approximately sevenfold without loss of validated hubs or citations. Queries specifying partial connectivity (at least $k$ of $N$ input genes) retain all named neighbors linked to $k$ or more distinct resolved anchors, and multi-constraint runs surface a live search-plan checkpoint that pauses for interactive term deselection when an extracted term has zero matches and offers one-click subset reruns for the closest partial overlap when full conjunctions are empty.

VERIPHYT supports model calls through the OpenAI API or OpenRouter, with separate configuration of the answer writer and path reviewer (Jev reviewer in Figure 2B). Definition queries first consult an indexed SQLite store of cited descriptions by entity name and aliases, falling back to graph records or full-text passage retrieval (returning up to six passages, at most two per paper and 1,200 characters per passage) while retaining all source identifiers.

#### Deterministic specialist routes, sequence search and domain-defined gene families

Before invoking the conversational language-model agent, both execution engines evaluate an ordered cascade of fail-closed deterministic handlers over local read-only SQLite sidecars (protein_v151.sqlite, go_v151.sqlite and definitions_v9.sqlite) and B-tree-indexed Neo4j records (entity_name_btree and entity_node_id). Any handler whose syntactic or data preconditions are not met returns no output without mutating run state.

For bare entity or identifier queries (single gene symbols, *Arabidopsis* AGI or crop locus identifiers, six- or ten-character UniProtKB accessions, metabolites, hormones, GO identifiers or family accessions containing no interrogative or relational verbs), the entity-summary route resolves canonical records across the protein, GO and definition stores, for example mapping AT4G33430 to *BAK1* (Q94F62), and executes a single anchor-seeded one-hop Neo4j query to aggregate Ontology v3 classes, MapMan4 bins (Schwacke et al., 2019)↗, root-deduplicated cited definitions (>= 55% five-character prefix overlap filter) and top relationships ranked by distinct supporting PubMed identifiers. When a user pastes a raw or FASTA nucleotide (30–15,000 nt) or protein (10–5,000 aa) sequence, VERIPHYT runs DIAMOND (Buchfink et al., 2021)↗ (blastx or blastp) against an *Arabidopsis* UniProt reference database, groups isoform hits under canonical AGI loci, scans Pfam hidden Markov model profiles (Paysan-Lafosse et al., 2025)↗ with HMMER (Eddy, 2011)↗ (hmmscan --domtblout) and links matched accessions to their corresponding :Entity nodes in Neo4j.

To prevent closely related transcription-factor and enzyme classes from collapsing into generic mid-level text ontology buckets, we defined 36 sequence-signature plant gene families ordered from multi-domain to single-domain Pfam and InterPro inclusion and exclusion rules (for example requiring PF06507 on auxin response factors [ARF, 687 graph entities] and excluding PF06507 from Aux/IAA proteins, alongside GRAS, TCP, Dof, GATA, BES1/BZR1, cytochrome P450 and PP2C phosphatase classes) and suppressed unassigned MapMan4 Bin 35 assignments in grouped summaries. Side-by-side domain comparisons resolve two to eight named genes or loci and align 1-based Pfam residue coordinates across proteins (such as contrasting PF00069/PF07714 kinase cores on *BRI1*, *BAK1* and *BIK1* with extracellular LRR repeats on *BRI1* and *BAK1*).

For combined GO x Pfam queries, the handler resolves requested species taxons, expands the target GO term across all is_a and part_of descendants in the

GO hierarchy (for example expanding GO:0005886 plasma membrane across 415 descendant terms covering 1,920 *Arabidopsis* genes, or GO:0006952 defense response across 172 descendants covering 2,467 genes) and intersects that gene set with proteins carrying all requested Pfam accessions, clans or multi-HMM catalytic families (such as PF00069, PF07714, PF00512 and catalytic lipid kinases for plasma-membrane kinases, or PF03106 for WRKY factors). The dark-proteome handler joins these sequence- and GO-verified cohorts with precomputed per-gene knowledge-graph statement counts (n_kg_rows, default threshold <= 5 or user-specified <= *N*), ranking sparsely cited genes with intact domain architectures and strong or moderate GO support (such as *LECRK58* and *CARK11* among plasma-membrane kinases, or *HIPP01* and *HIPP05* among 145 GO:0009506 plasmodesmal proteins) alongside the five most heavily cited cohort benchmarks. Clade-synthesis queries aggregate species distributions, co-occurring domain architectures, conserved active or binding sites, enriched GO terms and dark-member counts across any family, Pfam, InterPro or PANTHER entry (such as 168 *ARF* genes across 29 species or 330 PTHR11362 PEBP/florigen genes across 109 species). For translational *Arabidopsis*-to-crop prioritization, candidate homologs in target crop species are scored by shared specific PANTHER families or subfamilies (<= 2,500 members; +45 points), InterPro family clades (<= 2,500 members; +35), Pfam domain-architecture Jaccard similarity (+25), conserved InterPro active, binding or conserved sites (+10), specific GO biological-process or molecular-function terms (<= 1,800 genes; +15) and symbol stem conservation (+8), then partitioned into unstudied CRISPR candidates (n_kg_rows <= 2) and characterized crop benchmarks (n_kg_rows >= 3), as illustrated for *MYB46* (PTHR47997/IPR051953) and *OST1* (*SnRK2.6*).

#### Causal perturbation prediction, inverse CRISPR design and conflict detection

Forward differential-expression prediction operates deterministically on *Arabidopsis* AGI locus identifiers (AT[1-5CM]Gnnnnn, up to 5,000 loci per upload) at zero language-model cost. Client-side spreadsheet parsing reads .csv, .tsv, .txt and .xlsx files in the browser, automatically detecting locus columns, fold-change columns (log2FoldChange, logFC, LFC) and multiple-testing columns (padj, FDR, adj.P.Val, qvalue) so users can adjust false-discovery-rate and |log2FC| thresholds before submission. Cited graph edges linked to each input gene's canonical UniProt accessions are retrieved from Neo4j (with adaptive batching and retry splitting) and cached in a local zlib-compressed SQLite store (direction_cache.sqlite). Statements in which the input gene is the passive responder (for example transcript induction by a stress or hormone) are removed by surface-pattern filtering. Remaining causal statements receive a subject perturbation polarity of -1 for loss-of-function perturbations (mutant, knockout, CRISPR, T-DNA, RNAi or silencing) and +1 for gain-of-function perturbations (overexpression, ectopic or constitutive expression) or wild-type gene actions. Multiplying subject perturbation polarity by the verb effect sign (+1 for activation/promotion, -1 for repression/inhibition) and the user-supplied expression direction (+1 for up-regulated, -1 for down-regulated; e.g., Up: AT2G39800, AT3G14440; Down: AT4G39400 across 205 causal statements) yields a predicted +1 or -1 shift for each downstream target, pooled across supporting genes and distinct publications to separate concordant from conflicting predictions.

The inverse perturbation route evaluates the same causal sign rules in reverse. Given desired directional trait outcomes and optional protected traits, it retrieves causal loss-of-function and gain-of-function statements incident on the target trait nodes, infers whether a single-gene knockout (KO) or overexpression (OE) produces each desired shift, ranks candidate genes by distinct supporting publications and, when protected traits are specified, screens the one-hop causal profiles of up to 30 top-ranked perturbations for adverse effects on those traits. The contradiction and condition-switch route retrieves causal statements either between a specified effector–target pair or across all downstream targets of a regulator (such as 426 causal targets of *MYC2* in *Arabidopsis*), partitioning statements into promoting (+1), inhibiting (-1) and explicit no-effect (0) sets. Pairs with opposing evidence are retained; single publications (PMID or DOI) contributing both +1 and -1 statements on the same pair are flagged as within-paper condition switches (such as (Bours et al., 2013; Wang et al., 2013)↗↗ for light-versus-dark ethylene effects on hypocotyl elongation (Zhong et al., 2012)↗, and (Li et al., 2017)↗ for concentration-dependent abscisic acid effects on root growth) alongside extracted light, organ, stress or dose cues; and experimental basis annotations (r.basis) are grouped into direct biochemical, genetic perturbation, physiological/treatment and transcriptomic/correlative tiers. For binary mechanism checks between unambiguously resolved single-gene accessions (bridging aliases such as *SnRK2.6*/*OST1* and *SLAC1*/*OZS1*) and for multiple-choice questions, deterministic post-processing tallies unique supporting and opposing publications (deduplicating paired PubMed and DOI identifiers) and exposes the underlying verbatim graph statements.

#### Benchmark protocols, statistical analysis and web platform

We screened all 1,770 single-entity definition questions in the supplement (Yu et al., 2026)↗, excluding 1,078 questions whose target terms were generic phrases or fragments (361), non-biological labels (269), uninterpretable identifiers (262), non-plant biological terms (105) or corrupted names (81), leaving 692 questions for the original evaluation. After judging, we excluded the three resource questions and six tool/instrument questions, retaining both data-measurement questions on DMS reactivity and the acetylome (Figure 3A(ii)). For each of the 683 questions retained for the updated evaluation, Claude Haiku 5.5 compared fixed VERIPHYT answers against the published PlantScience.ai answers twice in reversed presentation orders (Wang et al., 2024)↗ (A/B blinded), scoring accuracy, factuality, relevance and comprehensiveness with web search available to the judge. This yielded 5,464 criterion judgments (Figure 3A(i)). For each criterion, we divided the number of wins by 1,366 judgments (683 questions × two orders), including ties. For the overall win rate, we pooled all 5,464 judgments. The 95% confidence intervals (2.5th–97.5th percentiles) were estimated from 5,000 bootstrap resamples of the 683 questions, keeping all eight judgments per question together. We report win rates by criterion (Figure 3A(iii)), presentation order (Figure 3A(iv)) and biological category (Figure 3A(v)).

For the 47 questions from the VERIPHYT interface, we developed the task-completion rubric after reviewing earlier evaluations. Claude Sonnet 5.5 compared anonymized answers in both orders, using saved text, tabs and tables, with Sonnet-generated summaries and selected excerpts for long tables. The judge selected the answer that more fully addressed the request or recorded a tie. Both systems gave the same correct answer to the yes/no question (Q42) and the multiple-choice question (Q47). Applying the fixed-answer rule changed three verdicts to ties, yielding four ties in total (Figure 3B(i) and Table S3).

The VERIPHYT web application pairs a FastAPI backend, Neo4j graph store, Milvus vector index and read-only SQLite sidecars with a React 19 and TypeScript interface. On the start page, an interactive 19-topic HTML5 canvas network links related biological example workflows. Specialist answer tables, grouped entity summaries and literature evidence rows share a single declarative TypeScript table engine (DataTable) providing status-by-facet count grids, shared seven-class knowledge-graph entity filtering, grouping by Ontology v3 class, MapMan4 bin or functional role, Name / ID / Both identifier toggles, GO confidence tooltips reporting evidence codes and UniProt-GOA overlap rates (45% for strong, 27% for moderate and 29% for weak assignments), paired PMID–DOI citation deduplication, species-independent folding of non-gene concepts and TSV export. Answer cards consolidate summary, grouped-entity, evidence-table, Cytoscape.js network graph (Franz et al., 2016)↗ with fCoSE as a layout option (Balci and Dogrusoz, 2022)↗ (with parallel edges between high-degree node pairs bundled by relationship category and PNG/SVG export), GO-prediction and Pfam domain-track views within keyboard-navigable panels alongside independent text- and icon-scaling controls.

### Supplemental Figures

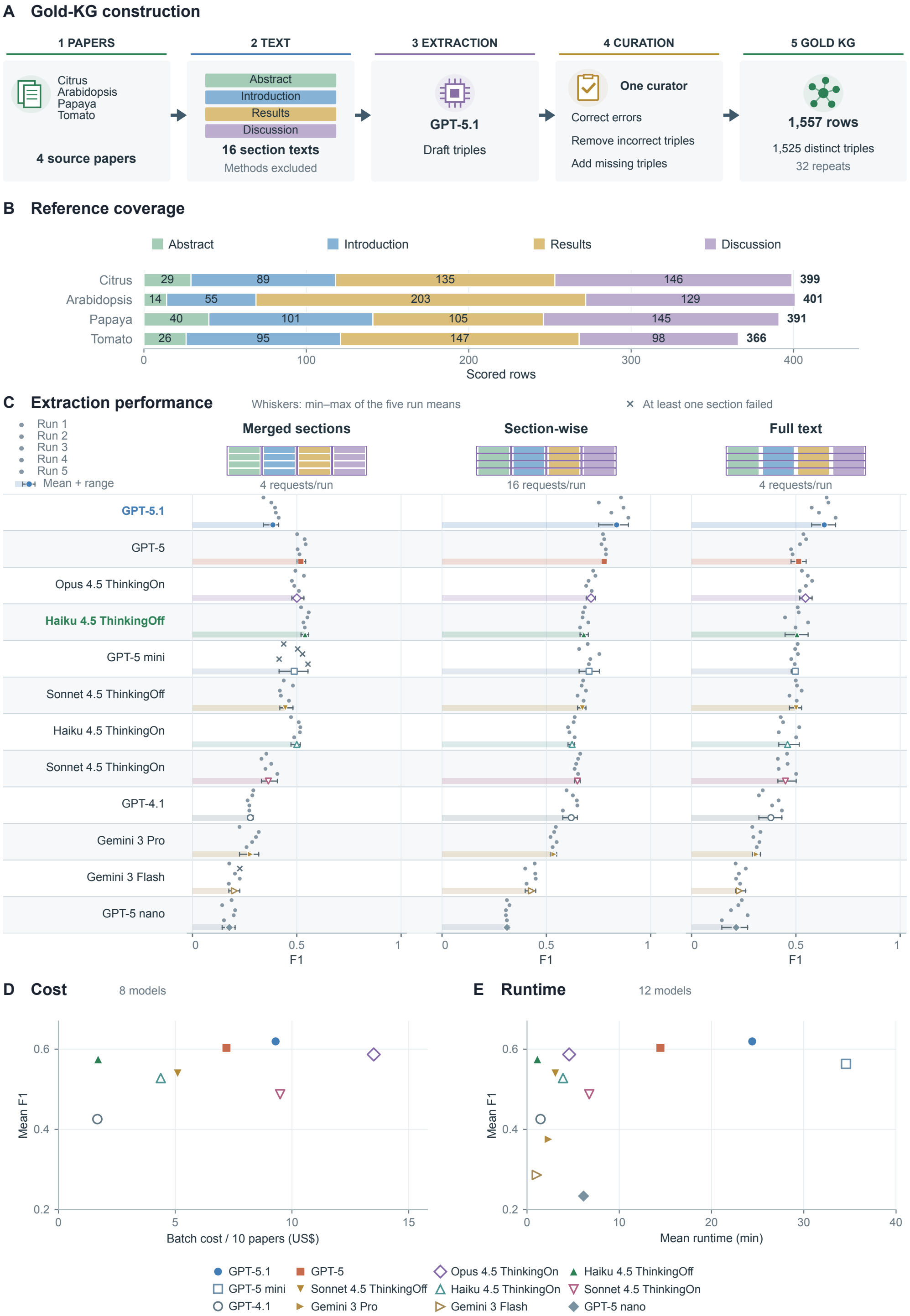


**Figure S1. Construction of the reference knowledge graph and benchmarking of triple extraction.** (A) 1 Papers. Four plant-biology papers provided the source material. 2 Text. Each paper contributed its Abstract, Introduction, Results and Discussion, giving 16 section texts. Methods were excluded. 3 Extraction. GPT-5.1 drafted triples from the section texts. 4 Curation. A human curator corrected errors, removed incorrect triples and added missing triples. 5 Gold KG. The curated reference knowledge graph contained 1,557 scored rows, including 1,525 distinct triples and 32 repeats. (B) Bar segments show the number of scored rows in each section. The label at the end of each bar gives the paper total. (C) Twelve model configurations were tested five times per input format. Each purple outline denotes one request. Inputs combined matching sections across papers (4 requests), treated each paper-section separately (16), or combined the retained sections of each paper (4). Dots show repeat means, bars show their mean and whiskers span their range. Crosses mark partially failed repeats, scored from the available results. (D) Extraction accuracy and cost. Each point shows one of eight model configurations. The horizontal axis gives the historical cost in US dollars for a separate batch of ten papers. The vertical axis gives overall F1 on the four-paper benchmark, weighting the three input formats and five repeats equally. (E) Extraction accuracy and runtime. Each point shows one of the 12 model configurations in the four-paper benchmark. The horizontal axis gives mean runtime in minutes, and the vertical axis gives overall F1 across the three input formats and five repeats.

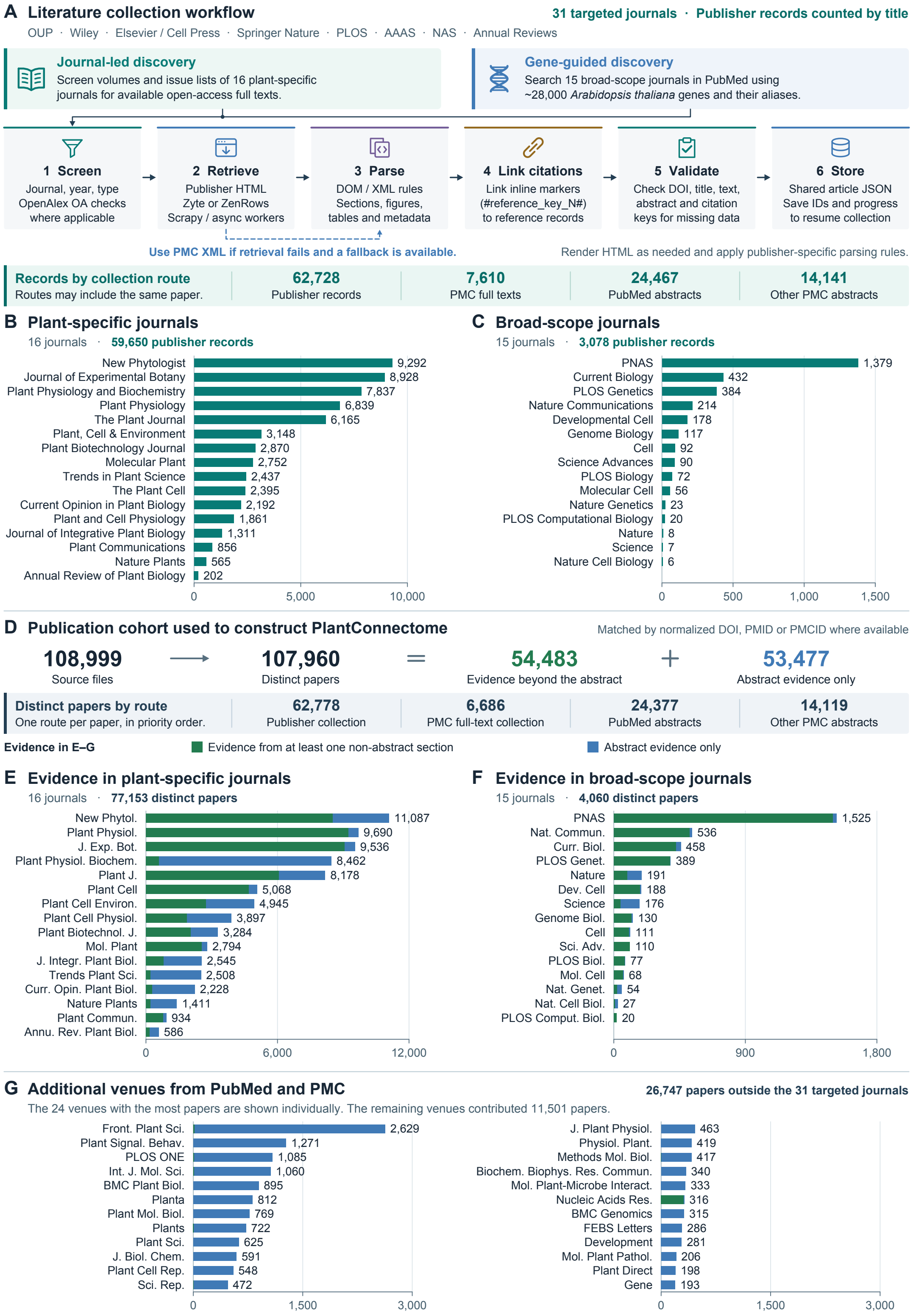


**Figure S2. Literature collection and publication coverage of PlantConnectome, related to Figure 1.** (A) Literature collection workflow. (1) Screen. We screened issue lists from 16 plant-specific journals for open-access full texts. To identify plant articles in 15 broad-scope journals, we searched PubMed using the names and aliases of approximately 28,000 *Arabidopsis thaliana* genes. We checked the journal, publication year and article type and verified open-access status in OpenAlex where applicable. (2) Retrieve. We retrieved articles in HTML from publishers’ websites. If retrieval failed, we used XML from PubMed Central (PMC) where available. (3) Parse. Publisher-specific parsers extracted metadata, abstracts, sections, figures and tables from HTML or XML. (4) Link citations. We linked inline citation markers to entries in each article’s reference list. (5) Validate. We checked for missing DOIs, titles, abstracts, article text and citation keys. (6) Store. We saved each article in a common JSON format and recorded article identifiers and collection progress so interrupted runs could resume. The collection snapshot included 62,728 publisher records, 7,610 PMC full texts, 24,467 PubMed abstracts and 14,141 other PMC abstracts. A paper could appear in more than one collection route. (B) The 16 plant-specific journals contributed 59,650 publisher records. (C) The 15 broad-scope journals contributed 3,078 publisher records. In B and C, we counted records by title within each journal and ranked journals by record count. (D) We matched 108,999 source files by normalized DOI and compatible PubMed or PMC identifiers where available, yielding 107,960 distinct papers. We assigned each paper to one collection route in the priority order shown from left to right. Of these papers, 54,483 contributed evidence from at least one section beyond the abstract and 53,477 contributed abstract evidence only. (E) Across all collection routes, 77,153 distinct papers appeared in the 16 targeted plant-specific journals. (F) The 15 targeted broad-scope journals accounted for 4,060 distinct papers. (G) A further 26,747 papers appeared in other venues. The 24 venues with the most papers are shown individually. The remaining venues contributed 11,501 papers. In E–G, green indicates evidence from at least one non-abstract section and blue indicates abstract-only evidence. Bar labels give totals. Horizontal scales vary by panel.

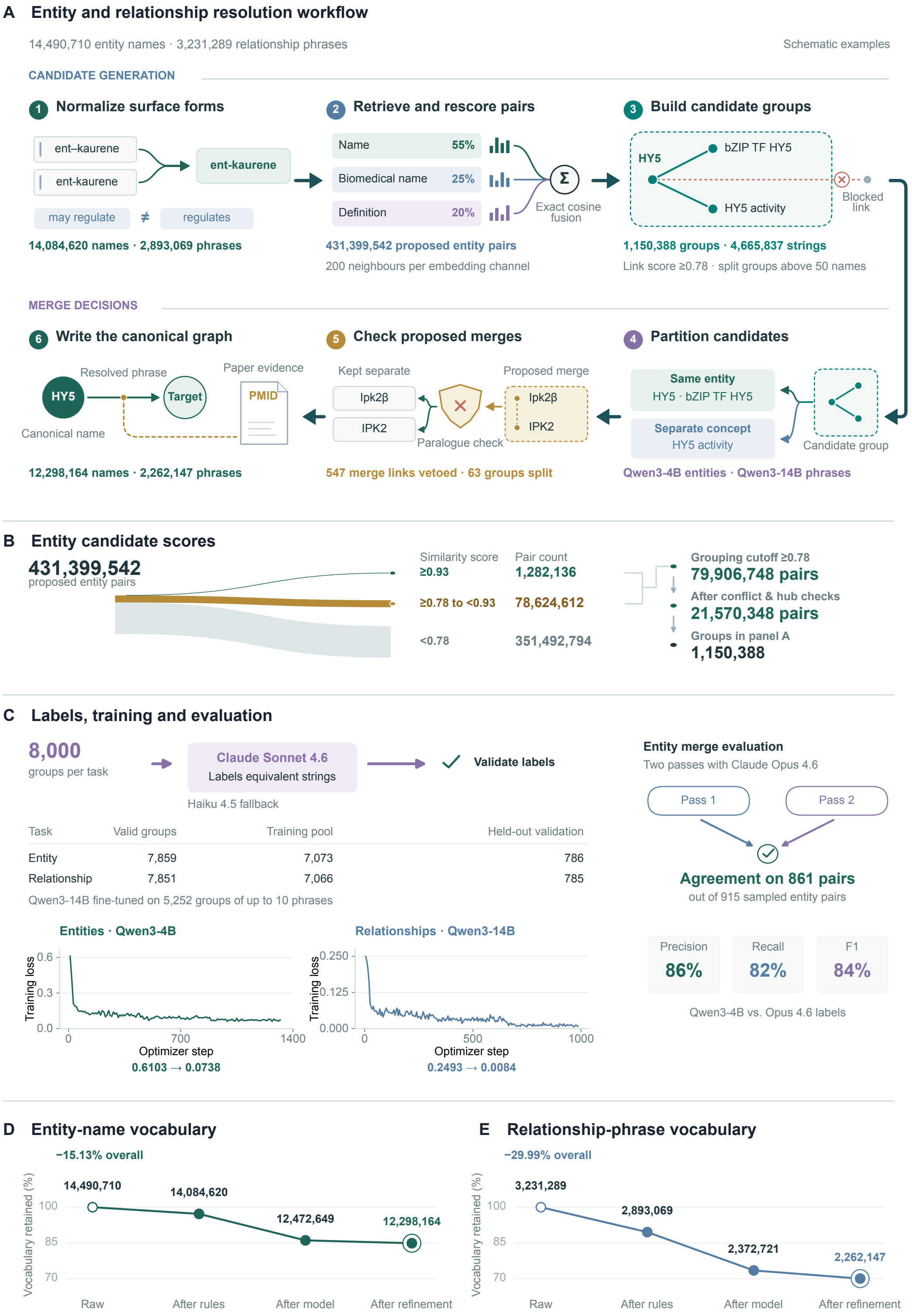



**Figure S3. Resolution of entity names and relationship phrases in PlantConnectome, related to Figure 1.** (A) 1 Normalize surface forms. We standardized entity names and relationship phrases while preserving qualifiers. 2 Retrieve and rescore pairs. We retrieved similar strings and recalculated their similarity scores. 3 Build candidate groups. We grouped strings linked by qualifying pairs. 4 Partition candidates. We fine-tuned separate QLoRA adapters for the two models. Qwen3-4B grouped equivalent entity names and Qwen3-14B grouped equivalent relationship phrases. 5 Check proposed merges. Gene-locus conflict checks vetoed 547 proposed links and split 63 groups. 6 Write the canonical graph. The resulting graph retained links to the source papers. The illustrated names and connections are schematic. (B) Of 431,399,542 proposed entity pairs, 79,906,748 met the similarity cutoff of 0.78. Conflict and hub checks retained 21,570,348 pairs. These links, together with deterministic equivalences and splitting of oversized groups, yielded 1,150,388 candidate groups. (C) Claude Sonnet 4.6 labelled 8,000 groups per task. Validation retained 7,859 entity groups and 7,851 relationship groups for training and held-out validation. The curves track training loss for the two Qwen models. Two independent Claude Opus 4.6 passes agreed on 861 of 915 sampled entity pairs. Against those agreed labels, Qwen3-4B achieved precision 0.86, recall 0.82 and F1 0.84. (D) Entity names. The vocabulary fell from 14,490,710 distinct names to 14,084,620 after rule-based normalization, 12,472,649 after the first model pass and 12,298,164 after refinement, a 15.13% reduction overall. The vertical axis shows the percentage of the original vocabulary retained. (E) Relationship phrases. The vocabulary fell from 3,231,289 distinct phrases to 2,893,069 after rule-based normalization, 2,372,721 after the first model pass and 2,262,147 after refinement, a 29.99% reduction overall. The vertical axis shows the percentage of the original vocabulary retained.

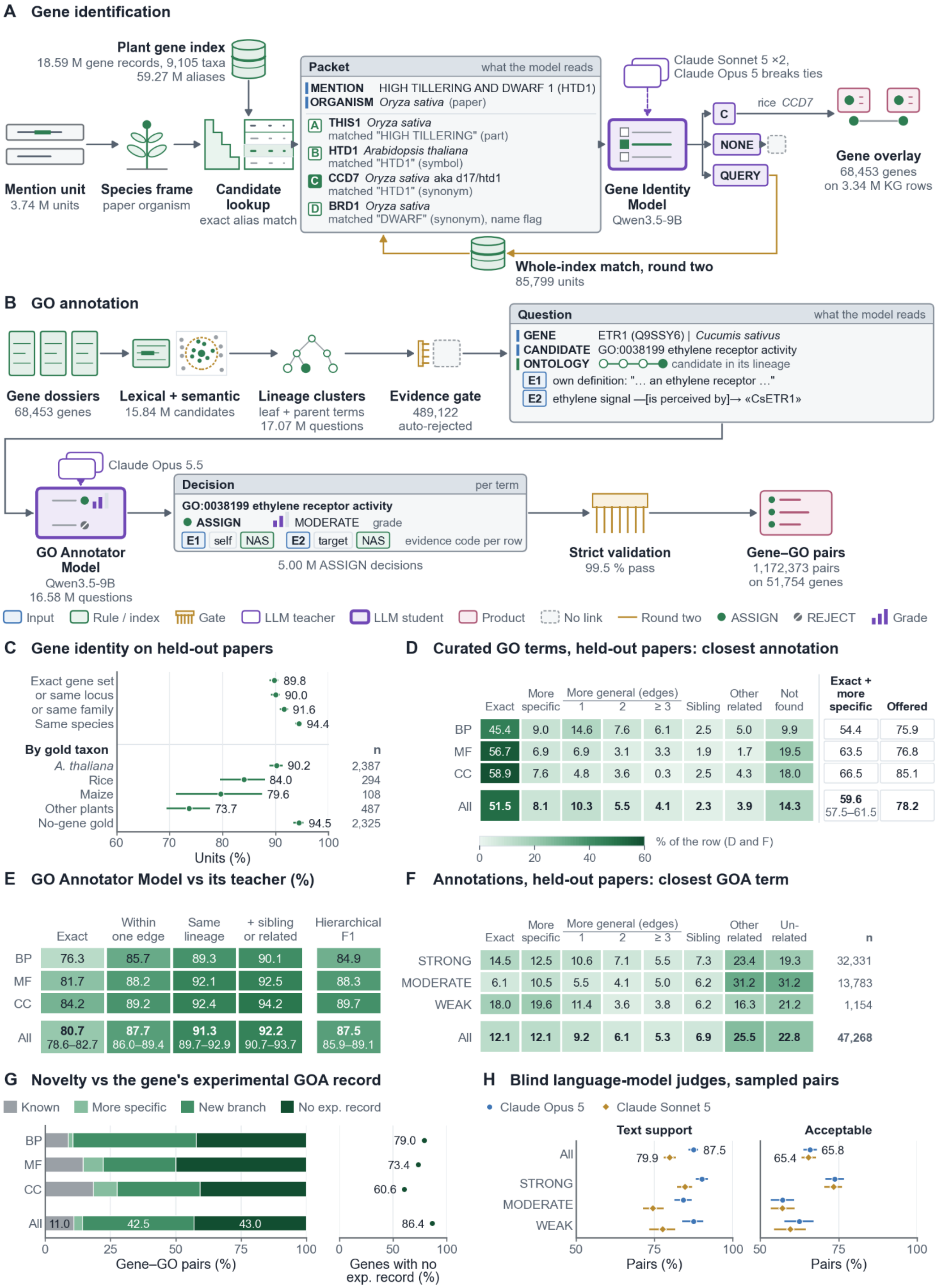



**Figure S4. Gene identification and Gene Ontology annotation in PlantConnectome.**

(A) Gene identification. Each unit is one gene-mention in one paper. The Gene Identity Model selects one or more candidate genes, no gene (NONE) or a second search for other gene names in an organism given by the model (QUERY). In the example, HTD1 in a rice paper is resolved to CCD7. (B) GO annotation. The GO Annotator Model accepts (ASSIGN) or rejects (REJECT) GO terms matched to the knowledge graph (KG) statements of each gene, and grades the evidence. (C) Agreement with reference labels for 5,653 gene mentions, in total and by species of the reference gene. "No-gene gold" marks mentions without a gene in the reference. (D) Curated UniProt-GOA terms ($n = 3,151$), classifies by the closest term assigned to the same gene. Other related terms share an ancestor below the root within three steps. "Offered" is the percentage for which the same or a more specific term was shown to the model. (E) Agreement between the GO Annotator Model and its teacher, Claude Opus 5.5, on 1,453 validation questions. Hierarchical F1 includes all ancestors. (F) Annotations ($n = 47,268$), classified by the closest UniProt-GOA term of the same gene, with all evidence codes included. (G) Gene–GO pairs compared with the experimental annotations of the same gene and GO aspect (left), and annotated genes without an experimental annotation in that aspect or, for All, in at least one annotated aspect (right). (H) Assessment of 3,090 gene–GO pairs by two language models. Text support means that a cited statement supports the term or a close neighbor. Acceptable means that the term is the one a curator would choose, or correct but too general. C, D and F use held-out papers. BP, biological process; MF, molecular function; CC, cellular component. Error bars and ranges are 95% bootstrap confidence intervals.

#### Supplemental Tables

The supplemental tables are provided in a separate workbook. For each of the 47 questions in Table S3, the downloadable ZIP archive contains both chatbots’ saved responses and the judge’s inputs, verdicts and explanations for each response order.
